# NAD+ dependent ribbon synapse deterioration contributes to age-associated mammalian scotopic vision decline

**DOI:** 10.64898/2026.12.21.775783

**Authors:** Yimin Zhou, Shuxiang Shi, Shuya Xu, Peimin Ma, Jiapeng Yin, Zhixian Cheng, Yunlu Xue

**Affiliations:** School of Life Science and Technology, ShanghaiTech University, Shanghai, China; Lingang Laboratory, Shanghai, China; Shenzhen Medical Academy of Research and Translation (SMART); Shenzhen, 518107, China

## Abstract

Rod-mediated vision declines with age in mammals, but the contribution of changes at the rod synapse is unclear. Using immunostaining, we detected age-associated loss of ribbon-associated proteins, including RIEBEY/CTBP2, in macaque and mouse retinas. In mice, deleting the CTBP2 in rods impaired scotopic retinal responses and visually guided behavior. We confirmed a reduction in the retinal levels of NAD+, a direct binding partner of CTBP2, in aged mice. Lowering NAD+ with NAMPT inhibitor reduced synaptic CTBP2 puncta and increased their ectopic localization in vivo. In aged mice, nicotinamide (NAM, a form of vitamin B3) supplementation restored puncta counts and improved scotopic contrast sensitivity, although some puncta remained ectopic. Rod-directed Nmrk1 expression, which augments the nicotinamide riboside (NR) to NAD+ biosynthesis in rods, also improved the rod CTBP2 puncta counts in aged mice. These results link retinal NAD+ availability to ribbon synapse organization in mammals and suggest that changes at rod synapses contribute to visual decline in scotopic light condition.

## Introduction

Seeing in dim light becomes more difficult with age. Alongside changes in the anterior segment of the eye, such as cataract and presbyopia, early deterioration of the rod pathway can contribute to declining scotopic visual function. In human eyes, rod density declines markedly, whereas the cone population is relatively preserved in the inferior retina (Curcio et al., 1993a). Deterioration of rod-mediated dark adaptation has been observed in some older adults, whose cone-dominant maculae remain clinically normal before advancing to age-related macular degeneration (AMD) (Curcio et al., 1993a; Owsley et al., 2016; Owsley et al., 2014; Zarubina et al., 2018). These findings suggest that rod-mediated dysfunction may precede overt cone abnormalities in the central retina, representing an early functional hallmark of retinal aging (Owsley and Curcio, 2026). Electroretinographic (ERG) recordings and behavioral measurements likewise show declining rod-mediated scotopic vision in old mice, while cone-mediated photopic vision is only mildly impacted (Kolesnikov et al., 2010). Morphological studies suggest that dendritic sprouting of the rod bipolar cell (RBC) accompanied by mislocalization of pre-synaptic rod terminals may contribute to this visual deterioration in rodents and human (Eliasieh et al., 2007; Liets et al., 2006a; Samuel et al., 2014; Samuel et al., 2011; Terzibasi et al., 2009).

Age-associated retinal dysfunction involves multiple cell types (Zhu et al., 2023a). In AMD, a disease with aging as a risk factor, the malfunction of retinal pigment epithelium (RPE) could lead to foveal cone dysfunction (Beatty et al., 2000; Si et al., 2023; Strauss, 2005). Other retinal diseases that are common among older people, including diabetic retinopathy, retinal vein occlusion, and glaucoma, are often associated with glial and ganglion cell dysfunction (Guttenplan et al., 2020; Murakami et al., 2025; Zhu et al., 2023b). Age-related vision loss has also been reported to associate with epigenetic and/or DNA methylation disorders in elder mouse ganglion cells (Lu et al., 2020), yet the relevance in humans is unclear. Against this broader background, it is unclear how normal aging affects rod synaptic organization and function, contributing to the deterioration of rod-mediate vision.

The nicotinamide adenine dinucleotide (NAD+)/Sirtuins pathway has been reported to slow aging and extend lifespan in yeast for decades (Guarente, 2011; Imai et al., 2000; Kaeberlein et al., 1999; Polymenis et al., 2012; Sinclair and Guarente, 1997). Subsequent studies detected declining NAD+ during normal aging in mouse and human tissues (Camacho-Pereira et al., 2016; Mouchiroud et al., 2013; Polymenis et al., 2012). NAD+ repletion increases animal lifespan and rejuvenates muscle stem cells in aged mice (Zhang et al., 2016). NAD+ deficiency is also reported as an early feature of several models of retinal dysfunction (Lin and Apte, 2018). In glaucoma-prone aged mice, declining retinal NAD+ levels increase neuronal vulnerability, whereas oral nicotinamide (NAM, an NAD+ precursor) or gene augmentation therapy with Nmnat1, a NAD+ biosynthesis enzyme, provide therapeutic protection against glaucoma (Williams et al., 2017). However, NAD+ depletion in adult mouse skeletal muscle does not disrupt tissue structure or function or accelerate aging (Chubanava et al., 2025). Moreover, daily intaking high-dose nicotinamide mononucleotide (NMN), an immediate precursor of NAD+, for 24 weeks did not ameliorate age-related dysfunction in hearing, hand strength, or other physiological abilities in older people (Igarashi et al., 2026). To date, the relationship between NAD+ metabolism and aging remains controversial.

The synapse of rod and cone photoreceptors present synaptic ribbons, which are electron-dense structure facilitating rapid and sustained neurotransmitter release (Schaeffer and Raviola, 1978). In addition to the photoreceptors, ribbon synapses are also presented in retinal bipolar cells, vestibular organ receptors, cochlear hair cells and pinealocytes. In this study, we used the distribution of RIBEYE (encoded by *Ctbp2* gene), a central component of synaptic ribbon with NAD+ binding domain (Thio, 2004), to assess the age-associated changes of rod ribbon synapses in macaque and mouse retinas. Rod-specific RIBEYE-CTBP2 deletion in mice was established to assay the contribution of rod CTBP2 to scotopic visual function. Depleting retinal NAD⁺ was further assessed for its contribution to the aging phenotype using a small molecule inhibitor, and NAM supplementation and rod-directed Nmrk1 expression were evaluated for their ability to ameliorate the aging phenotype.

## Results

### Rod-associated ribbon signals decline with age in macaque retinas

CTBP2 has two isoforms, a transcription factor (TF-CTBP2) and a core component of synaptic ribbons (RIBEYE-CTBP2) (Piatigorsky, 2001). Neurotransmitter vesicles tether to the RIBEYE-CTBP2 at the presynaptic terminal for readily release to the synaptic cleft. Both CTBP2 isoforms share a B domain (aa 21–445), whereas RIBEYE-CTBP2 has a unique A domain (Schmitz et al., 2000). For simplicity, we refer to the RIBEYE-CTBP2 as CTBP2 hereafter unless noted otherwise.

Previous studies have shown that aging leads to histological and electrophysiological changes in mouse and human retinas (Curcio et al., 1993b; Gierke et al., 2023; Jung et al., 2024; Kolesnikov et al., 2010; Samuel et al., 2014; Samuel et al., 2011). To examine aging in the non-human primate (NHP) retina, we initially collected the eyes from a 25-year-old male rhesus macaque, equivalent to ∼75 human years (Kubicki et al., 2019). The eyes showed apparent loss of CTBP2 signals in the rod synaptic terminals called rod spherules (saddle shape) and the inner plexiform layer (IPL) where retinal bipolar cells synapse with retinal ganglion cells, whereas the signals in cone pedicles remained largely unchanged. Similar observation was later made in a 20-year-old male cynomolgus macaques (**Figure 1A&E**). Bassoon (BSN), another critical component of the ribbon synapse (Dick et al., 2003; Dieck et al., 1998), was also reduced in the rod spherules of old macaque retina compared to young retinas (**Figure 1C**).

**Figure 1.**
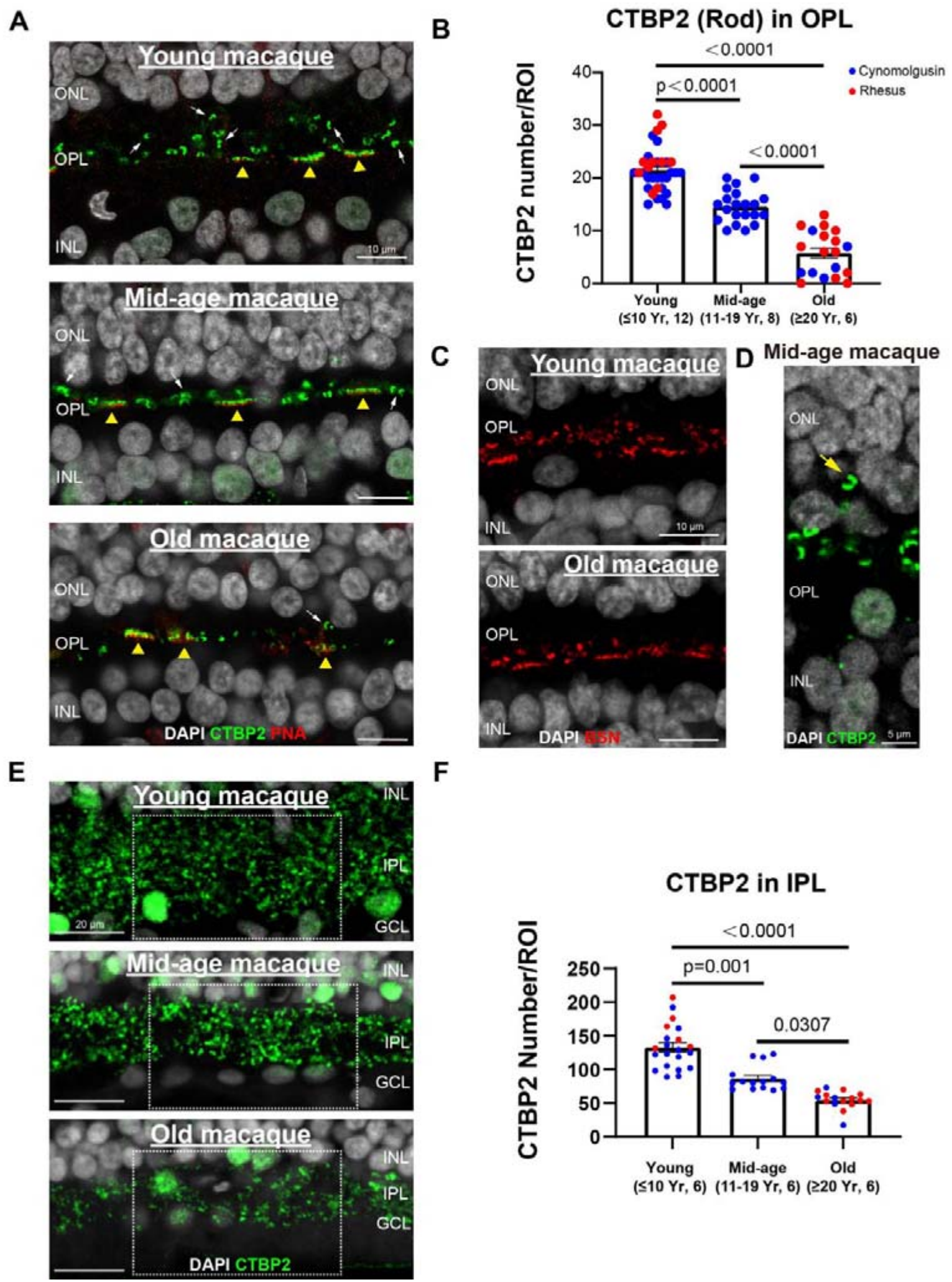
Age-related changes on ribbon synaptic signals in the mid-peripheral inferior retinas of macaques. (A) Representative immunofluorescence images of the outer plexiform layer (OPL) in young (4-year-old, male), mid-aged (13-year-old, female), and old (20-year-old, male) cynomolgus macaque mid-peripheral inferior retinas stained for CTBP2 (green) and PNA (red, a marker of cones). White arrows indicate rod spherule-associated CTBP2 signals; yellow arrowheads indicate cone pedicle-associated signals. (B) Quantification of rod spherule-associated CTBP2 signals per region of interest (ROI) in young, mid-aged, and old macaque retinas. Each data point represents one ROI; age ranges and numbers of retinas are shown in brackets. Red data points indicate rhesus macaques and blue indicate cynomolgus macaques. Data are presented as mean ± SEM; nested one-way ANOVA with Bonferroni’s test; p values are shown in the figure. (C) Representative images of Bassoon (BSN, red) staining in young (4-year-old, male) and old (20-year-old, male) cynomolgus macaque mid-peripheral inferior retinas. (D) Image of an ectopic CTBP2 signal extending into the outer nuclear layer (ONL) in a mid-aged (15-year-old, female) cynomolgus macaque retina. The yellow arrow indicates ectopic CTBP2 localization. (E) Representative images of CTBP2 staining in the inner plexiform layer (IPL) of young (4-year-old, male), mid-aged (13-year-old, female), and old (20-year-old, male) cynomolgus macaque mid-peripheral inferior retinas. Dashed boxes indicate the ROIs selected for analysis. (F) Quantification of CTBP2 puncta in the IPL across age groups. Each point represents one ROI; age ranges and numbers of retinas are shown in brackets. Red points indicated rhesus macaques and blue points indicate cynomolgus macaques. Data are presented as mean ± SEM; nested one-way ANOVA with Bonferroni’s test; p values are shown in the figure.

To assess age-associated CTBP2 changes in a larger sample size, we collected a total of 26 eyes from 13 macaques (8 cynomolgus <u>ma</u>caques and 5 rhesus macaques), ranging from 4 to 28 years of age, with a randomized sex distribution. The data from cynomolgus macaques and rhesus macaques were pooled together as the two species share similar lifespan and eyeball size (Augusteyn et al., 2016; Huber et al., 2025a) . These samples were grouped by the range of age into young (≤10 years old), mid-aged (11–19 years old), and old (≥20 years old) cohorts. Rod-associated CTBP2 signals of the old and mid-age groups were decreased by 71.7% and 32.0% compared to the young ones, respectively (**Figure 1B**). Among all examined retina sections, we noticed only one rod-CTBP2 signal ectopically located in the ONL of a mid-age macaque (**Figure 1D**). The CTBP2 signals in the IPL were decreased by 59.1% in the old group, and 35.7% in the mid-aged group, compared to the young group (**Figure 1E&F**), in addition to a reduction in the IPL thickness (**Figure S1A&B**). Despite the reduction in rod-CTBP2 signals, the outer nuclear layer (ONL) thickness was similar among the three age groups (**Figure S1C&D**), suggesting the loss of rod CTBP2 was not due to the loss of rod photoreceptors over aging in macaques.

### Rod ribbon-associated signals are reduced and mislocalized in aged mouse retinas

In the mouse retinas, CTBP2 puncta in rod spherules were indistinguishable from those in cone pedicles by shape (**Figure 2A**), but CTBP2 from rods dominate the signals in OPL as rods take up 97% of all photoreceptors (Jeon et al., 1998). The number of CTBP2 puncta in OPL was significantly lower in old (24-month-old) than in young (3-month-old) mouse retinas (**Figure 2A&B**), consistent with a previous study (Gierke et al., 2023). To determine if this reduction was originated from RNA level, we conducted Hybridization Chain Reaction fluorescence in situ hybridization (HCR-FISH) for the RIBEYE isoform of *Ctbp2* gene, revealing no difference between young (3-month-old) and old (24-month-old) mouse retinas (**Figure S2A&B**). Similar to old macaques, the IPL thickness also decreased with age in old mice (**Figure S3A&B**). Unlike old macaques, the retinas of old mouse showed prominent ectopic CTBP2 localization in the ONL (**Figure 2A**), consistent with previous reports of age-related synaptic changes in mice (Gierke et al., 2023; Samuel et al., 2014; Samuel et al., 2011). As CTBP2 is located at the presynaptic terminals, we next examined postsynaptic elements for any similar effects. GRM6 (also known as mGluR6), a glutamate receptor located to the RBC dendritic tips post-synaptic to the rod ribbon synapse, was also mislocalized to the ONL and lay adjacent to ectopic CTBP2 signals in old mouse retinas (**Figure 2C&D**). PKCα immunofluorescence likewise revealed ectopic RBC dendritic terminals (**Figure 2E**), similar to previous studies (Samuel et al., 2011).

**Figure 2.**
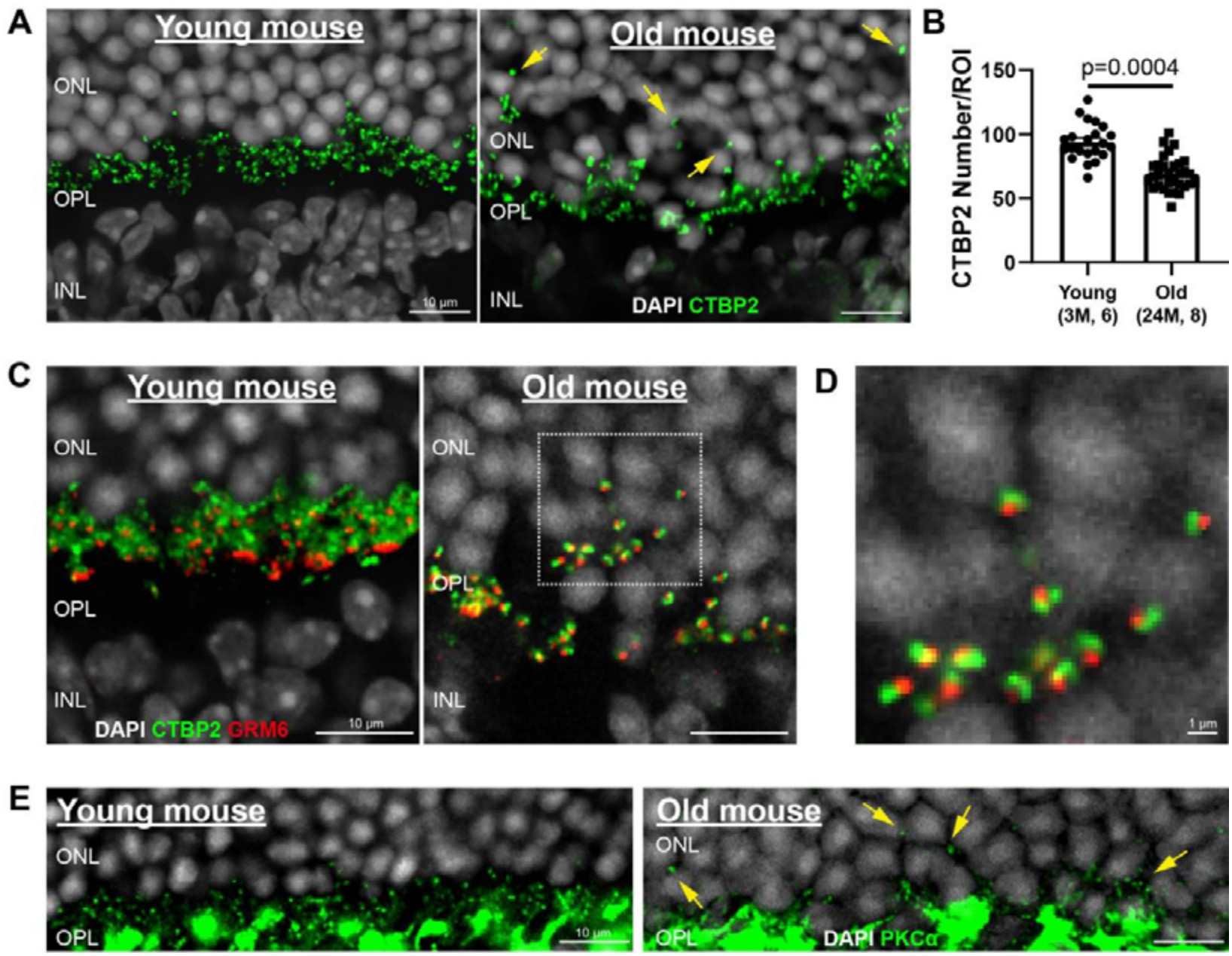
Age-related changes on ribbon synaptic signals in the retinas of C57BL/6J mice. (A) Representative images of CTBP2 (green) staining in young (3-month-old) and old (24-month-old) mouse retinas. Yellow arrows indicate ectopic CTBP2 signals in the ONL of old mouse retinas. (B) Quantification of CTBP2 puncta per ROI in young (3-month-old) and old (24-month-old) mouse retinas. Each point represents one ROI; ages and numbers of retinas are shown in brackets. Data are presented as mean ± SEM; nested t test; p values are shown in the figure. (C) Representative images of CTBP2 (green) and GRM6 (red) staining in young (3-month-old) and old (24-month-old) mouse retinas. The dashed rectangle indicates ectopic ribbon synapses in the old mouse retina, and is magnified in (D). (D) Magnified inset showing CTBP2 and GRM6 signals from (C). (E) Representative images of PKCα (green) staining in young (3-month-old) and old (24-month-old) mouse retinas. Yellow arrows indicate ectopic PKCα-positive rod bipolar cell processes or synaptic structures in old retinas.

### Rod-specific CTBP2 deletion impairs scotopic retinal responses and visual behaviors

To assess if the pre-synaptic CTBP2 is necessary to maintain the rod-RBC synaptic structure and scotopic vision in young mice, we selectively deleted RIBEYE-CTBP2 in rods using *Rho*-cre and *Ctbp2*-flox recombination system (*Rho*-cre;*Ctbp2^flox/flox^*) (Li et al., 2005; Maxeiner et al., 2016). Immunofluorescence confirmed the absence of rod-associated CTBP2 signals in the conditional knockout (cKO) retinas (**Figure 3A**). As rod CTBP2 was absent in the rod cKO retinas, the organization of rod synapse was assessed by BSN and GRM6 immunostaining. Compared to the control retinas, CTBP2 rod-cKO retinas presented fewer BSN and GRM6 puncta in quantity and more mislocalization to the ONL, revealing an aging-like manifestation (**Figure 3B-D**). PKCα immunofluorescence also confirmed the presence of ectopic RBC dendrites, which are post-synaptic to the rod spherules, in CTBP2 rod-cKO retinas (**Figure 3E&F**). To test whether the disruption of a postsynaptic component could reciprocally affect presynaptic ribbon organization, we examined CTBP2 signals in retinas from *Grm6* knockout mice. CTBP2 puncta were reduced and mislocalized in *Grm6^-/-^* retinas (**Figure S4**).

**Figure 3.**
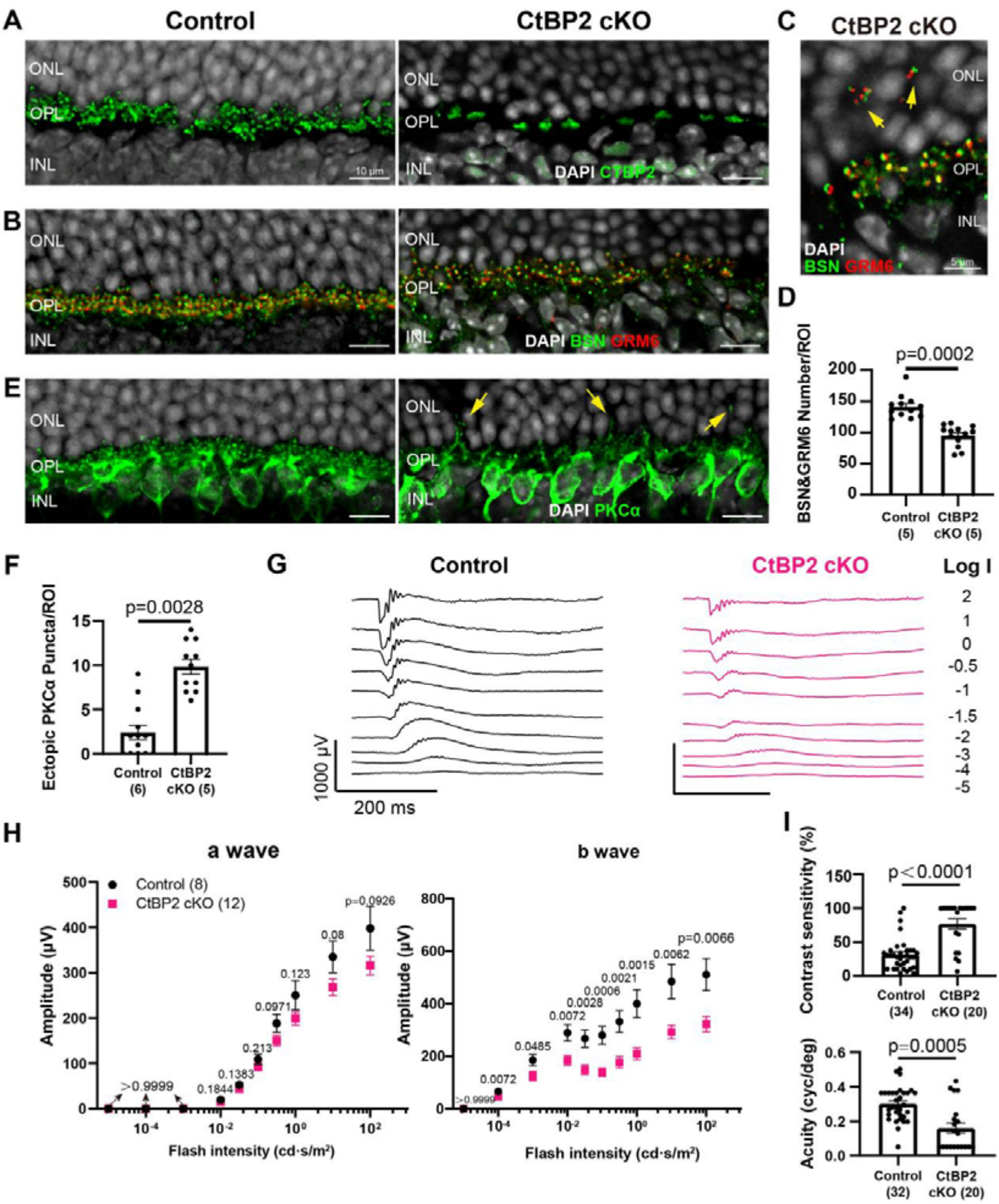
Effect of rod-specific RIBEYE-CTBP2 deletion in ribbon synaptic organization and scotopic retinal responses of young mice on C57BL/6J background. (A) Representative images of CTBP2 (green) staining in *Rho-cre* (control) and *Rho-cre;Ctbp2^flox/flox^* conditional knockout (CTBP2 rod-cKO) retinas (1.5-2 month-old). (B) Representative images of BSN (green) and GRM6 (red) staining in control and CTBP2 cKO retinas. (C) Representative images of Bassoon (green) and Grm6 (red) staining in CTBP2 cKO mouse retinas. Yellow arrows indicate ectopic ribbon synapses. (D) Quantification of BSN- and GRM6-positive puncta per ROI in control and CTBP2 cKO retinas. Each point represents one ROI; numbers of retinas are shown in brackets. Data are presented as mean ± SEM; nested t test; p values are shown in the figure. (E) Representative images of PKCα (green) staining in control and CTBP2 cKO retinas. Yellow arrows indicate ectopic PKCα-positive rod bipolar cell synaptic structures in conditional knockout retinas. (F) Quantification of ectopic PKCα puncta per ROI in control and CTBP2 cKO retinas. Each point represents one ROI; numbers of retinas are shown in brackets. Data are presented as mean ± SEM; nested t test; p values are shown in the figure. (G) Representative scotopic ERG traces recorded from control and CTBP2 cKO mouse retinas at increasing flash intensities. (H) Quantification of scotopic ERG a-wave and b-wave amplitudes in control and CTBP2 cKO mouse retinas. N indicates the number of mice tested. Data are presented as mean ± SEM; multiple unpaired t tests; p values are shown in the figure. (I) Quantification of scotopic visual spatial contrast sensitivity and scotopic visual acuity in control and CTBP2 cKO mouse retinas. N indicates the number of eyes, as two eyes from the same animal were measured independently based on a previous study (Douglas et al., 2005). Data are presented as mean ± SEM; unpaired two-tailed Mann-Whitney test; p values are shown in the figure.

To assay the functional impacts of rod-specific CTBP2 deletion, scotopic optomotor assays and electroretinography (ERG) were conducted. Scotopic ERG showed a largely preserved a-wave, which reflects the function of rod phototransduction, but a markedly reduced b-wave, which reflects the light response of RBCs, in CTBP2 rod cKO mice across a wide range of flash intensities (**Figure 3G&H**). Scotopic optomotor behavioral assays showed significantly reduced threshold of contrast sensitivity and spatial frequency (i.e. visual acuity) in CTBP2 rod-cKO mice compared with the Cre controls (**Figure 3I**). Thus, deleting CTBP2 in rods impaired both retinal signaling and scotopic visual behaviors. In normally aged C57BL6/J mice (22 month-old), both a- and b-wave amplitudes were reduced relative to those in 3-month-old young mice (**Figure S5**), in agreement with a previous report (Kolesnikov et al., 2010), which characterized the ERG and optomotor behaviors of ≈30 month old B6D2F1/J strain.

### Lowering retinal NAD+ recapitulates features of the aged retinal ribbon phenotype

The TF-CTBP2 has been reported to assemble into tetramers under high NAD(H) conditions through its NAD+-binding B domain (Bellesis et al., 2018; Erlandsen et al., 2022; Jecrois et al., 2021; Thio, 2004). NAD+ levels decline with age in several organisms (Camacho-Pereira et al., 2016; Mouchiroud et al., 2013; Polymenis et al., 2012), and decrease in retinas of DBA/2J mice with age (Williams et al., 2017). These observations motivated us to test whether reduced retinal NAD+ availability in old retinas is sufficient to disrupt RIBEYE-CTBP2 organization and induce ribbon synaptic deterioration.

Retinal NAD+ levels were 74.0% lower in old (24-month-old) mice than in young (3-month-old) mice (**Figure 4A**). Unlike TF-CTBP2 (Erlandsen et al., 2022), we failed to purify RIBEYE-CTBP2 using similar conditions due to protein insolubility (**Figure S6**), precluding a direct in vitro assessment of oligomerization under high NAD(H) conditions. We therefore used an indirect approach to examine whether lowering NAD+ availability could dissociate RIBEYE aggregates in vitro. Rat CTBP2-GFP fusion protein driven by a CMV promoter was expressed in 293T cells similarly to a previous study (Schmitz et al., 2000). Nampt-IN-1 (hereafter iNampt), an inhibitor of nicotinamide phosphoribosyltransferase (NAMPT), the rate-limiting enzyme of the NAD+ salvage pathway converting NAM to NMN (**Figure 4B**), was added to the cell culture to lower the intracellular NAD+ level. The intracellular CTBP2-EGFP signals showed a less aggregated pattern with iNampt treatment compared with vehicle control (**Figure S7**).

**Figure 4.**
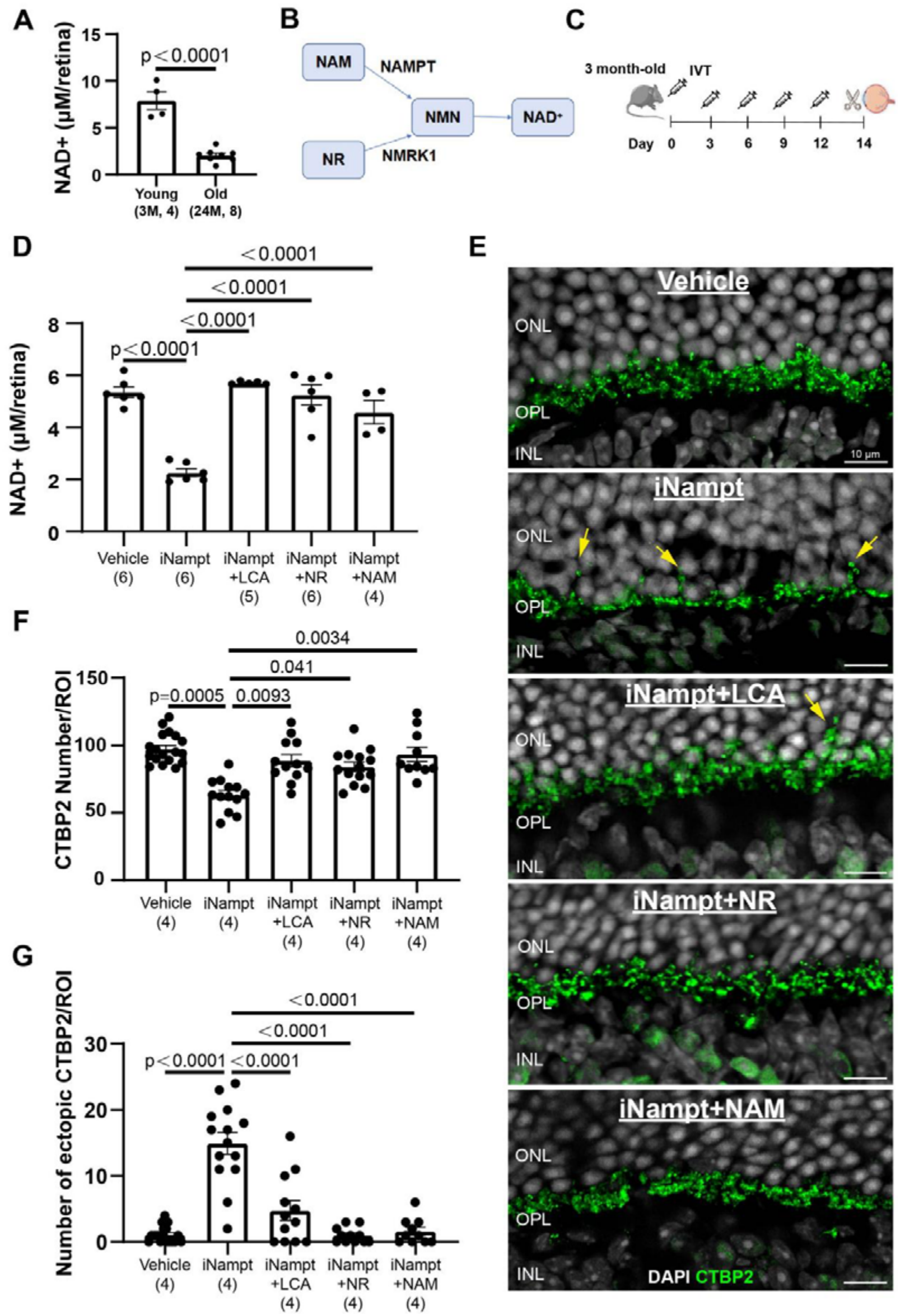
Effect of retinal NAD+ depletion and supplements in ribbon synaptic organization of C57BL/6J mice. (A) Retinal NAD+ levels in young (3-month-old) and old (24-month-old) mouse retinas. Ages and numbers of retinas are shown in brackets. Data are presented as mean ± SEM; unpaired t test; p values are shown in the figure. (B) Pathway of NAD+ metabolism related to this study (Cantó et al., 2015). (C) Schematic of the intravitreal (IVT) injection schedule. Young mice received vehicle, Nampt-IN-1 (an inhibitor of Nampt, i.e. iNampt, 0.417 mg/ml), iNampt plus LCA (0.3125 mg/ml), iNampt plus NR (1 mg/ml), or iNampt plus NAM (2.5 mg/ml) every 3 days for 2 weeks. Retinas were collected on day 14. (D) Quantification of NAD+ levels across the vehicle (control), iNampt, and iNampt plus LCA, NR, or NAM (treated) groups. N indicates the number of retinas. Data are presented as mean ± SEM; ordinary one-way ANOVA with Bonferroni’s test; p values are shown in the figure. (E) Representative images of CTBP2 (green) staining in retinas treated with vehicle, iNampt, or iNampt together with LCA, NR, or NAM. Yellow arrows indicate ectopic CTBP2 signals. (F) Quantification of CTBP2 puncta per ROI across the control and treated groups. Each point represents one ROI, and N indicates the number of retinas. Data are presented as mean ± SEM; nested one-way ANOVA with Bonferroni’s test; p values are shown in the figure. (G) Quantification of ectopic CTBP2 puncta per ROI in control and treated groups. Each point represents one ROI, and N indicates the number of retinas. Data are presented as mean ± SEM; nested one-way ANOVA with Bonferroni’s test; p values are shown in the figure.

Next, we tried to lower the in vivo NAD+ levels of retinas by direct intravitreal administration of the iNampt every 3 days for 2 weeks in young mice (**Figure 4C**). Retinas collected on day 14 showed a 57.7% reduction in NAD+ levels (**Figure 4D**). iNampt treatment reduced the number of CTBP2-positive puncta in OPL, increased their ectopic localization to ONL, and reduced IPL thickness reminiscent to the effects of normal aging (**Figure 4E-G and Figure S3**). Some mice were allowed to recover for 3 weeks before tissue collection (**Figure S8A**), yet the iNampt-induced synaptic deterioration persisted without improvement (**Figure S8B-D**).

To test if restoring NAD+ availability could ameliorate the ribbon synaptic deterioration in this rapid chemical-induced model, we co-administrated nicotinamide riboside (NR, a NAD+ precursor, **Figure 4B**), NAM, or lithocholic acid (LCA, anti-aging via sirtuin/AMPK activation (Qu et al., 2025a; Qu et al., 2025b)), with iNampt to mouse eyes. NR, NAM and LCA each increased retinal NAD+ levels relative to iNampt treatment alone, restored the number of CTBP2 signals, and reduced their ectopic localization (**Figure 4E-G**).

### Nicotinamide improves retinal ribbon and scotopic visual behaviors in aged mice

NAM, a form of Vitamin B3, is an affordable and easy-to-absorb molecule to augment retinal NAD+ level. NAM has been previously reported to increase blood and retina NAD+ levels in mice, protecting retinal ganglion cells against age-related glaucoma (Christen et al., 2026; Williams et al., 2017). We therefore tested whether long-term NAM supplementation could improve the RIBEYE-CTBP2 related phenotypes in naturally aged mice via intraperitoneal injection (**Figure 5A**). At 20 months of age, mice showed a nonsignificant trend toward fewer CTBP2 puncta compared to the young, suggesting a potential time point for protective intervention (**Figure 5B&C**). We administered intraperitoneal NAM injections (1000 mg/kg) to 20-month-old mice daily for 8 weeks. By 22-month-old, NAM treated retinas presented a significantly higher number of CTBP2 puncta in OPL compared to the vehicle treated ones, to a level similar to the 3-month-old young ones, despite of the presence of ectopically localized signals in ONL (**Figure 5B-D**). NAM treatment also improved the age-related reduction in IPL thickness (**Figure S3A&B**). Scotopic optomotor testing showed that NAM increased spatial contrast sensitivity in 22-month-old mice to a level comparable to that of 3-month-old young controls (**Figure 5E**). To differentiate if NAM treatment restores or protects retina against ribbon synaptic loss, we also administered NAM daily for 3 weeks after the iNampt treatment, which induced ribbon synaptic deterioration that cannot be spontaneously resolved as shown in Figure S8 (**Figure S9A**). After the treatment, the total number of OPL CTBP2 signals increased, and fewer signals were ectopically localized in ONL, suggesting a possible restoring effect by NAM on the rod-RBC synapses in addition to the protective effects (**Figure S9B-D**).

**Figure 5.**
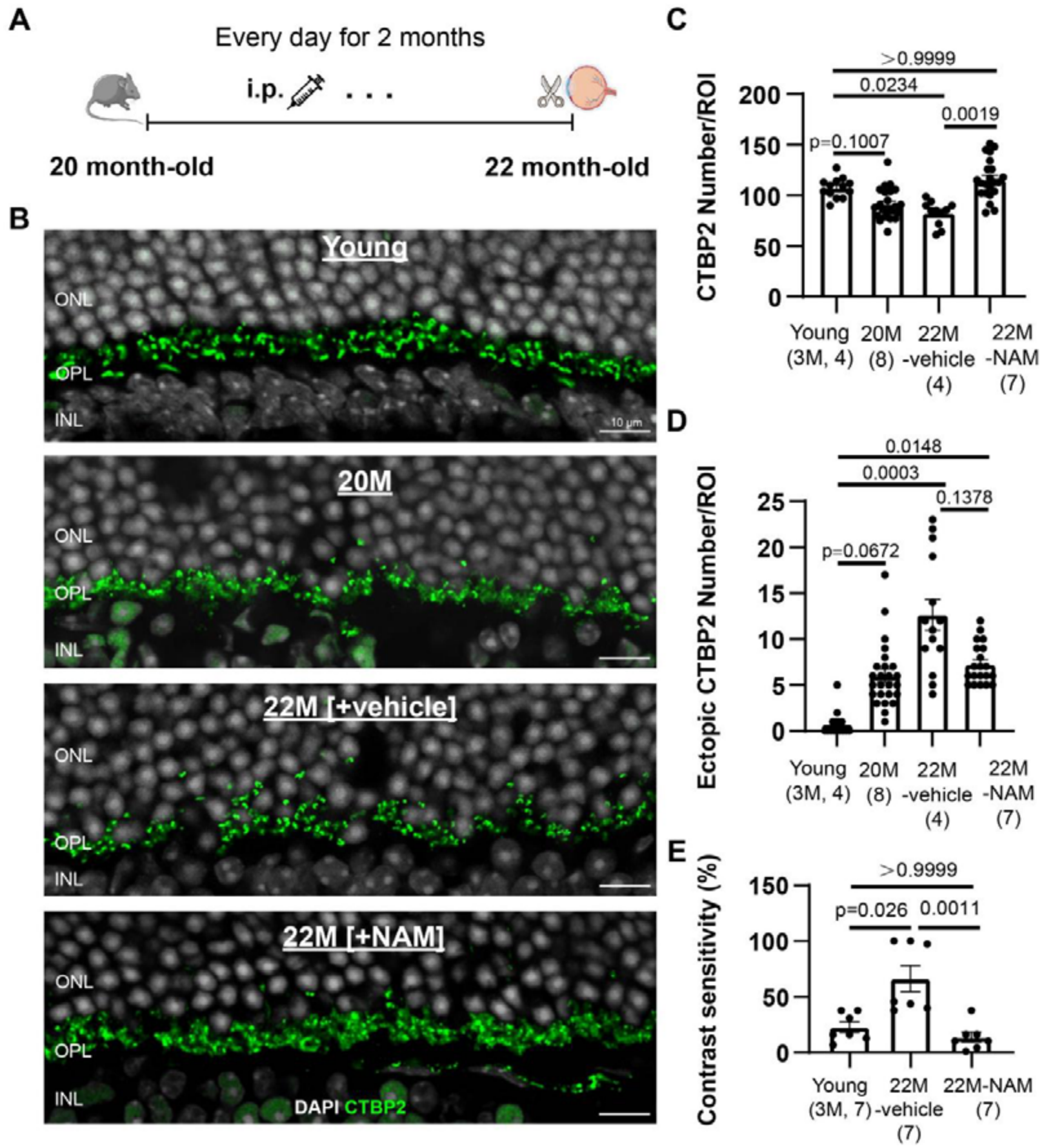
Effect of NAM supplementation on rod ribbon synapses and scotopic visual function in old C57BL/6J mice. (A) Schematic of the NAM treatment schedule. Starting at 20 months of age, mice received daily intraperitoneal (i.p.) injections of vehicle (water; control) or NAM (1000 mg/kg) for 8 weeks. Retinas were collected at 22 months of age. (B) Representative images of CTBP2 (green) staining in retinas from young mice, 20-month-old mice, and 22-month-old mice treated with vehicle or NAM. (C) Quantification of CTBP2 puncta per ROI across the experimental groups. Each point represents one ROI; ages and numbers of retinas are shown in brackets. Data are presented as mean ± SEM; nested one-way ANOVA with Bonferroi’s test; p values are shown in the figure. (D) Quantification of ectopic CTBP2 puncta per ROI across the experimental groups. Each point represents one ROI; ages and numbers of retinas are shown in brackets. Data are presented as mean ± SEM; nested one-way ANOVA with Bonferroni’s test; p values are shown in the figure. (E) Scotopic spatial contrast sensitivity in young mice, 22-month-old control mice, and 22-month-old mice treated with NAM. N indicates the number of eyes. Data are presented as mean ± SEM; nonparametric Kruskal-Wallis test with Dunn’s test; p values are shown in the figure.

### Rod-directed Nmrk1 expression partially corrects rod ribbon abnormalities in aged mice

As NAM had to be administrated repetitively and at a high-dose to sustain the retinal NAD+ level, we hoped to develop a single-shot gene therapy to support the long-term NAD+ availability in the aged retina. *Nmrk1* gene encodes nicotinamide riboside kinase 1 (NMRK1), which is a rate-limiting enzyme for NR to NMN conversion (**Figure 4B**), supplementing the NAD+ biosynthesis. HCR-FISH showed close-to-null *Nmrk1* RNA expression in the ONL (dominated by the rods) of 24-month-old mouse retinas, compared to the 3-month-old young ones of abundant positive signals (**Figure 6A&B**). *Nampt* RNA was also significantly reduced in the ONL of old retinas, yet the signals were largely preserved (**Figure 6C&D**). For catalytic activities, the presence of an enzyme is often more critical than a high level. Thus, *Nmrk1* could be a better gene for augmentation treatment than *Nampt* to reverse and/or protect rods from synaptic aging. We generated AAV-Rho-Nmrk1, an AAV vector specifically expressing NMRK1 in rods driven by a human rhodopsin promoter, to enhance NAD+ biosynthesis via restoring NR utilization in the rod photoreceptors. AAV-Rho-Nmrk1 was administered intravitreally to 24-month-old mice at a dose of 1.7 × 10^10^ vg/eye, and the retinas were collected 6 months later at 30-month-old (**Figure 6E**). Compared with age-matched control retinas, AAV-Rho-Nmrk1-treated retinas contained a higher number of CTBP2-positive puncta and fewer ectopic signals (**Figure 6F-H**).

**Figure 6.**
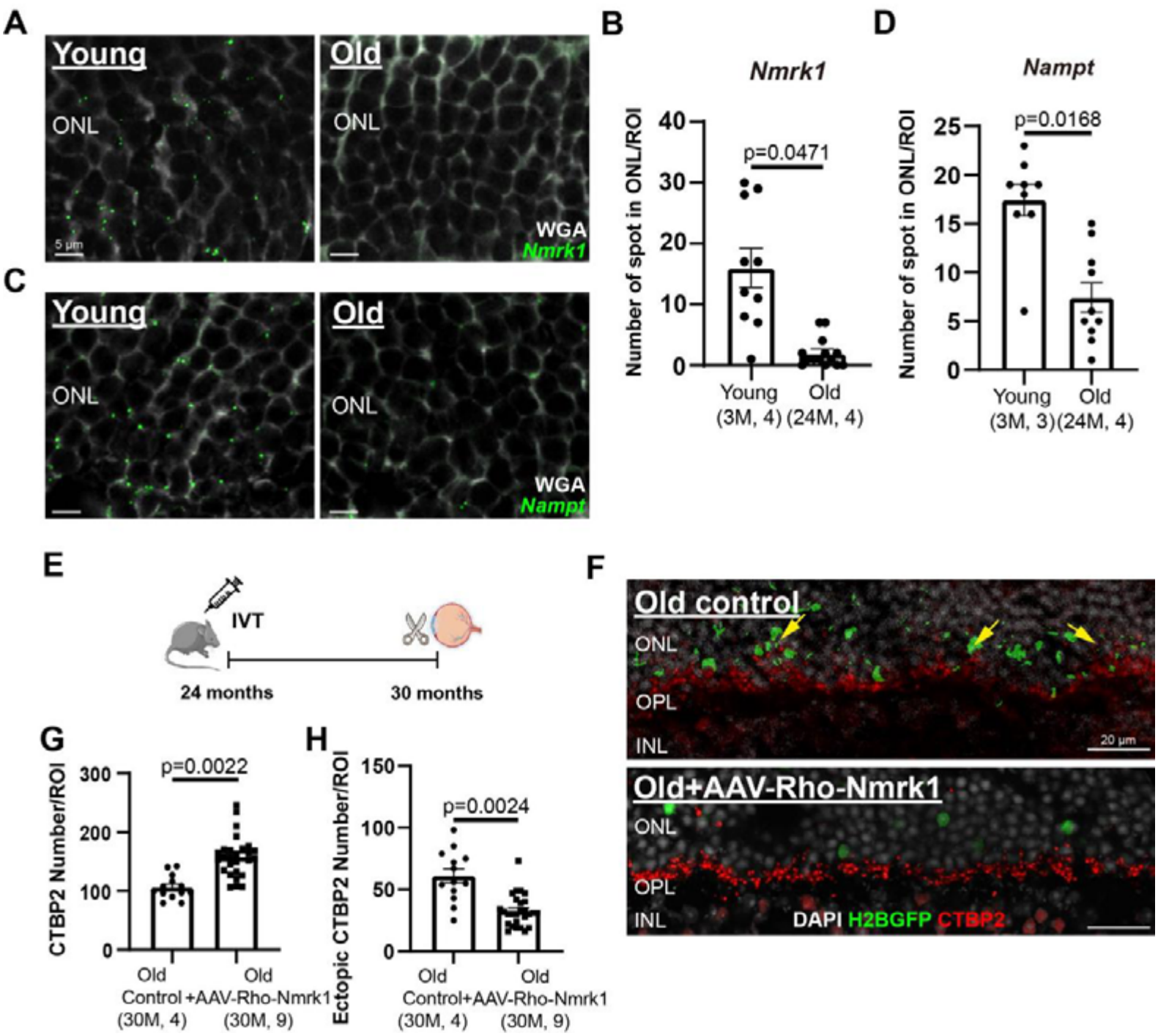
Effect of AAV-mediated Nmrk1 expression on age-associated CTBP2 abnormalities in old C57BL/6J mouse retinas. (A) Representative HCR-FISH images showing *Nmrk1* (green) RNA expression in the ONL of young (3-month-old) and old (24-month-old) mice. WGA is shown in white. (B) Quantification of *Nmrk1*-positive signals in the ONL of young and old mouse retinas. Each point represents one ROI; ages and numbers of retinas are shown in brackets. Data are presented as mean ± SEM; nested t test; p values are shown in the figure. (C) Representative HCR-FISH images showing *Nampt* (green) RNA expression in young and old mouse retinas. WGA is shown in white. (D) Quantification of *Nampt*-positive signals in the ONL of young and old mouse retinas. Each point represents one ROI; ages and numbers of retinas are shown in brackets. Data are presented as mean ± SEM; nested t test; p values are shown in the figure. (E) Schematic of the AAV-Rho-Nmrk1 (1.7×10^10^ vg/eye) injection timeline. AAV was injected intravitreally into 24-month-old mice, and retinas were collected at 30 months of age. (F) Representative images of CTBP2 (red) in old control and AAV-Rho-Nmrk1-treated old mouse retinas. AAV-RedO-H2BGFP (green, 3×10^9^ vg/eye) was co-injected to verify AAV infection. Yellow arrows indicate ectopic CTBP2 signals. (G) Quantification of CTBP2 puncta per ROI in old control and AAV-Rho-Nmrk1-treated old mouse retinas. Each point represents one ROI; ages and numbers of retinas are shown in brackets. Data are presented as mean ± SEM; nested t test; p values are shown in the figure. (H) Quantification of ectopic CTBP2 puncta per ROI in old control and AAV-Rho-Nmrk1-treated old mouse retinas. Each point represents one ROI; ages and numbers of retinas are shown in brackets. Data are presented as mean ± SEM; nested t test; p values are shown in the figure.

### Pineal gland ribbon-associated signals are unchanged in aged mouse brain

Similar to rods, the ribbons of cochlear and vestibular hair cell synapses have also been reported to reduce with aging (Okur et al., 2023; Xie et al., 2026). However, it is unclear how aging would affect the synaptic ribbons of pinealocytes. To address this question, we collected pineal gland tissue from mouse brain, quantified CTBP2-positive ribbon synaptic signals in pinealocytes from young (3-month-old) and old (24-month-old) ones, and found no obvious difference between the two groups (**Figure 7A&B**). This lack of difference is similar to CTBP2 in the macaque cone pedicles (**Figure 1A**), suggesting heterogenous effects of aging across tissue and cell-types (**Figure 7C**).

**Figure 7.**
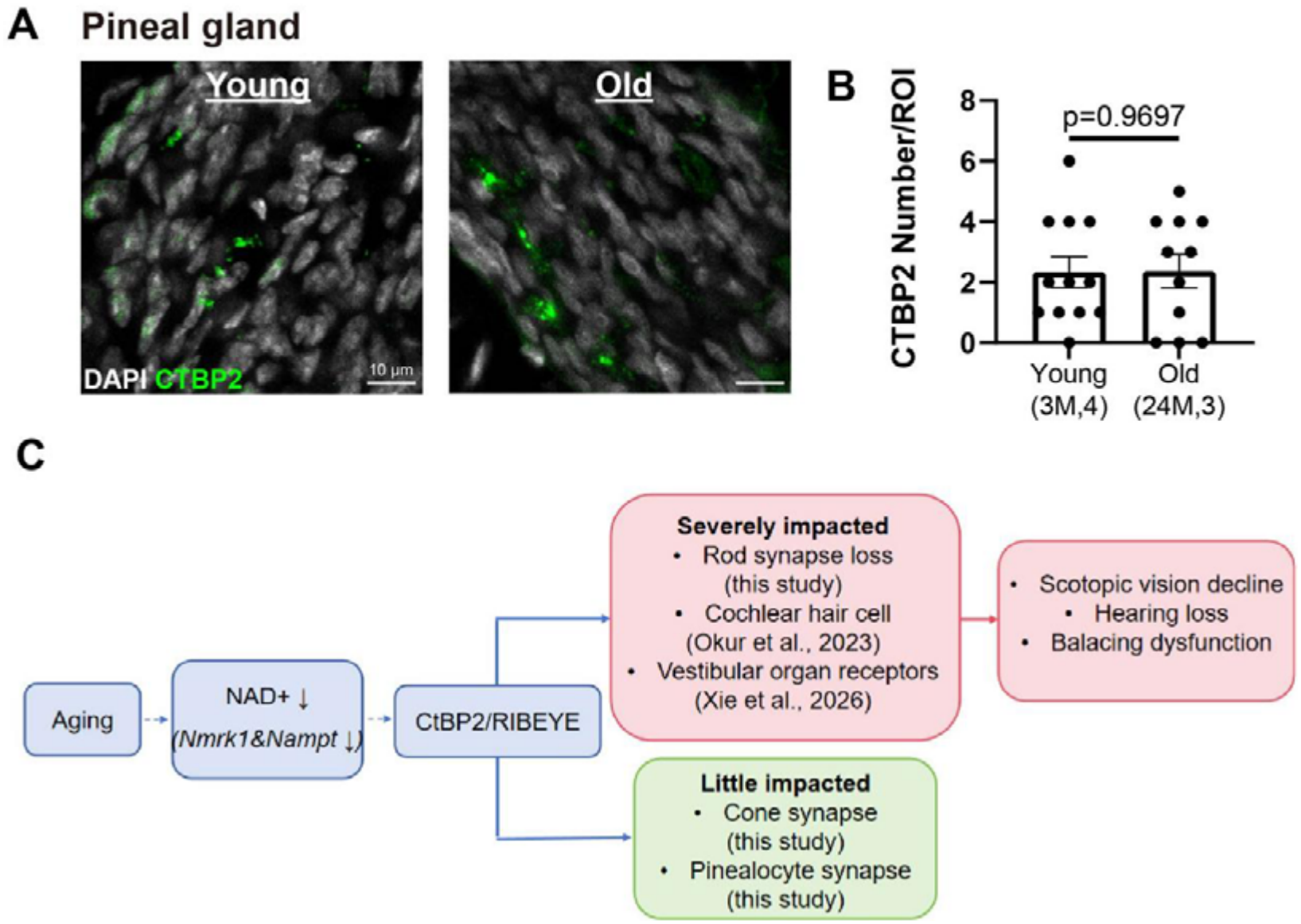
Effect of aging on ribbon synaptic signals in the pinealocytes of C57BL/6J mice. (A) Representative images of CTBP2 (green) immunostaining in pineal glands from young (12-week-old) and old (24-month-old) mice. (B) Quantification of CTBP2 puncta in pineal glands from young and old mice. Each point represents one ROI; ages and numbers of pineal glands are shown in brackets. Data are presented as mean ± SEM; nested t test; p values are shown in the figure. (C) The summary of age-associated ribbon synaptic changes in various tissue and cell types.

## Discussion

This study links changes at rod ribbon synapses to declining vision in dim light over aging in mammals. Ribbon-associated CTBP2 signals deteriorate with age in macaque and mouse retinas. In mice, retinal NAD+ declined with age, and lowering NAD+ with a Nampt inhibitor (Nampt-IN-1) rapidly reproduced key features of the aged ribbons in two weeks. Augmenting the NAD+ replenishing pathways could ameliorate the ribbon synaptic changes during normal aging, similar to the rapid chemical-induced model. These findings support a contribution of NAD+ availability to ribbon synapse organization.

### Implications on human retina aging

In this and other studies, rods and rod-mediated vision appeared to be more prone to natural aging than the cone-pathway in mice, macaques and humans. Unlike those in mice, the rod ribbon synapses in mid-age and old macaque retinas presented almost no detectable mislocalization, but a more dramatic loss in number (**Figure 1**). We hypothesized that human rod ribbons would be similarly affected by aging, as macaques were primate and phylogenetically closer to human than rodents. Human donor eyes, which would be critical for CTBP2 immunostaining, were difficult to obtain immediately post-mortem in China due to regulations. Human retina organoids did not normally carry well-organized synaptic structures (Gao et al., 2026). We therefore could not test this hypothesis directly with human or human-derived samples. In a previous study, RBC dendritic sprouting was observed in human retina, but staining of rod ribbon synaptic markers, such as CTBP2 and BSN, was absent (Eliasieh et al., 2007). PKCα antibody, which worked well for mice in this study, did not reveal RBC dendritic tips in the macaque retinas due to unclear reason(s) (**Figure S10**). Nevertheless, the disruption of rod-to-RBC synaptic localization alone might not be as functionally meaningful as the loss of core synaptic transmission proteins, such as CTBP2 and GRM6, as suggested by the anti-aging effects of NAM in vivo (**Figure 5**).

Other than synaptic deterioration, the aged human retinas present reduced number of rods, but this was not observed in the macaque retinas in this study (**Figure S1**). Since the lifespan of human is about three times that of the macaques, loss of rods could be more pronounced with advanced age after the initial loss of rod synapses in humans. In mice, the a-wave amplitude of scotopic ERG was reduced in addition to the decreased b-wave amplitude (**Figure S5**), suggesting compromised rod phototransduction with age. In addition, the IPL thickness was reduced in both macaque and mouse with aging (**Figure S1 & S3**), consistent with human IPL thickness reduction observed through in vivo optical coherence tomography (OCT) imaging (Demirkaya et al., 2013). These observations suggested that age-related loss of human night vision could be a complicated process that additionally involved rod cell death, phototransduction deterioration, and downstream bipolar-to-ganglion cell connection changes. Nevertheless, the genetic ablation of CTBP2 in rods alone was sufficient to impair mammalian night vision (**Figure 3**), suggesting rod ribbon synapse as a functionally pivotal structure prone to normal aging. Overall, our results indicated that the loss of rod-CTBP2, which onset before the loss of rod synapse and rods, is a key hallmark of retinal aging.

### Potential mechanism of action

Our results indicated that the change of rod RIBEYE-CTBP2 protein, but not RNA, correlated with normal aging in mice (**Figure 2 & Figure S2**). As both of TF-CTBP2 and RIBEYE-CTBP2 contain a NAD+ binding domain, the multimerization of TF-CTBP2 is directly modulated by NAD+ level (Bellesis et al., 2018; Erlandsen et al., 2022; Schmitz et al., 2000; Thio, 2004), while RIBEYE-CTBP2 aggregation broke down with Nampt inhibitor treatment in vitro (**Figure S7**). Under an extreme NAD+ biosynthesis-deficient conditions induced by the genetic deletion of NAMPT, rods rapidly died (< 6 weeks) (Lin et al., 2016). During normal aging, a mild drop of NAD+ level, which could be caused by Nmrk1 and/or Nampt transcriptional inactivation (**Figure 6**), could directly impair RIBEYE-CTBP2 aggregation and deteriorate the rod ribbon synaptic function. In parallel, a previous study observed that the phosphorylated-AMPK was decreased in aged mouse retina, triggering RBC sprouting (Burger et al., 2020; Samuel et al., 2014) . Disruption of LKB1, which is upstream of AMPK phosphorylation, phenocopied RBC sprouting in young mice (Samuel et al., 2014). As NAD+, Sirtuins, LKB1, AMPK and mitochondria are tightly coupled to balance energy homeostasis (Gomes et al., 2013; Luongo et al., 2020; Pillai et al., 2010; Qu et al., 2025b), it is difficult to differentiate these players as mediators vs. modulators, or direct vs. indirect effectors in synaptic changes (Sanes and Lichtman, 1999). Nevertheless, using AAV-mitoRFP sensor (Brodier et al., 2021; Hood et al., 2003), our preliminary data showed that rod mitochondria functions similarly between a 3-month-old and a 19-month-old, an age before the onset of rod CTBP2 loss, retina (**Figure S11**).

Another interesting notion was the intertwined pre- and post-synaptic relationship. Both pre- and post-synaptic markers were mislocalized and lost in old mice (**Figure 2**) (Gierke et al., 2023; Liets et al., 2006b; Samuel et al., 2011). Both CTBP2 (pre-synaptic) rod-cKO and GRM6 (post-synaptic) KO mice presented mislocalization and loss of synapses (**Figure 3 & Figure S4**) (Tsukamoto and Omi, 2014). Deletion of BSN (pre-synaptic) or LKB1 in bipolar cells (post-synaptic) also led to ectopic rod-RBC synapses (Dick et al., 2003; Samuel et al., 2014). We could not rule out the aging effects also exert on post-synaptic RBCs, or the involvement of additional molecular players, yet our model of rod aging was the simplest (**Figure 7C**), supported by evidence of rescue with NAD+ precursors and rod-directed gene augmentation of a NAD+ biosynthesis enzyme in vivo (**Figure 4-6**).

### Effects of tissue and cellular heterogeneity

In addition to the presence in retina, ribbon synapses are also in cochlear hair cells, vestibular organ receptors and pinealocytes. In non-retina neural systems, age-dependent hearing loss and balance dysfunction were accompanied with cochlear hair cell and vestibular ribbon synapse loss (Xie et al., 2026; Xiong et al., 2020). Short- or long-term administration of NR restored hair-cell ribbon synapse number and partially ameliorated age-related hearing loss in mice (Okur et al., 2023). Pinealocytes synthesize melatonin, which modulates sleep cycle and improves the sleep quality of the elderly by oral supplementation (Zhdanova et al., 2001). However, there was no age-related reduction of human plasma melatonin (Zeitzer et al., 1999) and age-related loss of ribbon synapse in pinealocytes of gerbils or human (Hasegawa et al., 1990; Swietoslawski, 1999), consistent with our observation in C57BL/6J mouse (**Figure 7**). In addition, cone photoreceptors were affected differently by aging compared to rods. Unlike rods, we did not observe obvious alterations of cone ribbon synapses in old macaques, consistent with previous studies in human and mice (Curcio et al., 1993a; Jackson et al., 1999; Kolesnikov et al., 2010). The mechanism of this cone vs. rod difference is to be explored. Overall, mammalian ribbon synapses, which share the CTBP2-based structure, are differentially affected by normal aging, with a high tissue and cellular heterogeneity, implicating the challenge to hunt for a generic anti-aging strategy across different biological systems.

### Limitations of this study

Our study had several limitations. First, limited by the availability of samples, two species of macaques were pooled together for analysis. Although cynomolgus macaque and rhesus macaque are closely related species with broadly comparable life histories, age matching ideally should rely on species- and sex-specific survival distributions with a larger sample size (Huber et al., 2025b). Second, we lacked direct biophysical evidence to support a NAD+ dependent aggregation of RIBEYE-CTBP2 similar to TF-CTBP2 (Bellesis et al., 2018). Finally, NAM was administered to old mice at only one high concentration (1000mg/kg), lacking dose-ranging study. Our results therefore indicated a potential anti-aging concept, not a clinical protocol. Within these limits, this study proposed a mechanism in which age-related NAD+ decline impaired rod ribbon synapse organization, contributing to scotopic visual dysfunction of mammals.

## Methods

### Animals

Old (18 to 30 months) and young adult (∼3 months) C57BL/6J wild-type mice were obtained from Southern Model Organisms (SM-001) and Charles River (catlog #219). *Rho-cre* mice were obtained from Jackson Laboratory (strain #015850). The *Ctbp2* conditional mutant (*Ctbp2^flox/+^*) mice were made in house based on descriptions from previous studies (Maxeiner et al., 2016; Mesnard et al., 2022). In this animal, *loxP* sequences flank the RIBEYE-CTBP2 A-domain exon, resulting in knockout of the RIBEYE isoform rather than the transcription factor isoform. To delete RIBEYE-CTBP2 expression in rod photoreceptors, *Ctbp2^flox/+^ mice* were crossed with *Rho-cre* mice to generate *Rho-cre; Ctbp2^flox/flox^* mice. The *loxP* sequences flanked the unique RIBEYE A-domain exon, as previously described (Maxeiner et al., 2016), specifically deleting RIBEYE-CtBP2 expression in rod photoreceptors. Mice were housed under specific-pathogen-free conditions on a 12-h light/12-h dark cycle at 22 ± 2°C and 50% ± 10% humidity, with food and water available ad libitum. All mouse procedures were performed at Lingang Laboratory and approved by its Institutional Animal Care and Use Committee (IACUC; protocol NZXSP-2022-4).

### Processing of macaque eyes

Macaque eyes were collected from animals during their termination experiments in Lingang Laboratory and the Center for Excellence in Brain Science and Intelligence Technology of Chinese Academy of Sciences (CAS). No animals were euthanized specifically for the present study, and no additional samples were processed and unreported. Care of macaques was in accordance with the Guide for the Care and Use of Research Animals, and all termination experimental protocols were approved by the Animal Studies Committees of Lingang Laboratory (IACUC protocol NZXSP-2025-002) and the CAS Center for Excellence in Brain Science and Intelligence Technology (IACUC protocol CEBSIT-2020021). A total of 26 eyes were collected from male cynomolgus macaques (*Macaca fascicularis*) aged 4, 5, 6, 7, and 20 years, female cynomolgus macaques aged 12, 13, 15, and 19 years, male rhesus macaques (*Macaca mulatta*) aged 8, 9, and 25 years, and a female rhesus macaque aged 28 years. As part of the terminal procedures, animals were typically administered overdoses of tiletamine–zolazepam (Zoletil-50) and dexmedetomidine to achieve deep anesthesia and analgesia, followed by perfusion fixation with 4% paraformaldehyde (PFA) in phosphate-buffered saline (PBS). The eyes were collected after perfusion, immersed in 4% PFA, and kept on ice until further processing. For inter-institutional transport of ocular tissues within Shanghai, the required tissue-transfer permit was obtained in advance from the Shanghai Municipal Forestry Administration. Upon receipt, eyes were transferred to fresh 4% PFA for 48 h at 4°C, and protected from light. The fundus of eyes was dissected to obtain 5 mm in diameter circular pieces with punch biopsy. Only inferior region of mid-peripheral fundus, which was adjacent to the macula, was processed for further analysis.

### Tissue preparation and immunochemistry

For mouse retinal samples, animals were anesthetized with isoflurane, and the eyes were enucleated and dissected into eyecups. Eyecups were perfused with 4% PFA for 15 min. Frozen sections were prepared as described previously (Avilés et al., 2025; Xue et al., 2021). Antibody staining was performed using a procedure similar to that described previously (Wang et al., 2014). A CTBP2 antibody targets the B domain (aa 361 - 445) was used to detect the RIBEYE-CTBP2 protein (BD Transduction Laboratories, AB_399431). Primary antibodies were used at the following dilutions: CTBP2, 1:1000; Bassoon (Abcam, ab82958), 1:500; GRM6 (ABclonal, WG-06272), 1:100; and PKCα (Abcam, ab31), 1:500. Secondary antibodies were used at 1:1000, including donkey anti-rabbit IgG 647 (Merk, SAB4600177), donkey anti-mouse IgG 488 (Thermo Fisher, A-21202), Anti-guinea pig CF594 (Sigma-Aldrich, SAB4600096-250UL). PNA (Vector Laboratories, RL-1072-5) was used at 1:1000 to label the cone extracellular matrix, WGA was used at 5ng/ml (Biotium, 29027) and DAPI (Yeasen, 40728ES03) was used at 1:1000 for co-staining with secondary antibodies.

For mouse pineal gland samples, the calvaria with the attached pineal gland was removed after transcardial perfusion and fixed in ice-cold 4% PFA for 10 minutes. The pineal gland was carefully dissected from the calvaria and cryoprotected in 30% sucrose solution. Tissue was then incubated overnight at 4 °C with gentle agitation in a 1:1 mixture of 30% sucrose solution and optimal cutting temperature (OCT) compound. Tissue was embedded in OCT compound, cryosectioned and stained as described above.

For macaque samples, frozen cross-sections were prepared, and antibody staining was performed using procedures similar to those described above. Stained sections were imaged using a confocal microscope (FV3000, Olympus) with 40× or 100× objectives or a confocal microscope (Stellaris5, Leica) with a 63× objective. Images were analyzed using ImageJ software. Several regions of interest (ROIs) were randomly selected from the retina to quantify CTBP2 signals, with nested analysis used to avoid pseudo-replication. Statistical analyses included 12 eyes from 6 young macaques, 8 eyes from 4 mid-aged macaques, and 6 eyes from 3 old macaques. The data from cynomolgus macaques and rhesus macaques were pooled together as similar lifespan and eyeall size (Augusteyn et al., 2016; Huber et al., 2025a). The distribution of data from two species were similar in the same age group.

### Retinal NAD⁺ measurement

Mice were anesthetized with isoflurane, and retinas were dissected in PBS on ice. NAD+ extraction and measurement were performed according to the instructions for the Enhanced NAD+/NADH Assay Kit with WST-8 (S0176S, Beyotime).

### Plasmid construction

Gibson assembly was used to clone plasmids as described previously (Gibson et al., 2009; Rabe and Cepko, 2020; Xue et al., 2021). DNA fragments were amplified from existing cDNA templates or synthesized commercially (Genewiz, Suzhou, China). Components included AAV2 ITRs, the human Rho promoter (−800 to +6 bp fragment) (Allocca et al., 2007), SynP136 promoter (Jüttner et al., 2019; Xue et al., 2021), mitoRFP (Brodier et al., 2021; Hood et al., 2003), WPRE3 and SV40 late polyadenylation sequences (Choi et al., 2014), and TLR9io2 (Chan et al., 2021). Plasmids were amplified in Stbl3-competent Escherichia coli and validated by XmaI digestion to assess ITR integrity, Sanger sequencing across assembly junctions, and complete plasmid sequencing (Genewiz, Suzhou, China). Rat CTBP2-EGFP driven by CMV promoter was constructed by Viva Biotech as previously described (Schmitz et al., 2000). AAV-RedO-H2BGFP and AAV-SynP136-H2BGFP were a gift kindly from Cepko Lab of Harvard University (Busskamp et al., 2010; Xue et al., 2021).

### AAV preparation

AAV vectors were packaged in recombinant AAV7m8 capsids (Dalkara et al., 2013), using the AAV293 cell line, harvested from cell pellets and purified using an iodixanol gradient as previously described (Grieger et al., 2006; Xiong et al., 2015). The titer of each AAV batch was determined using protein gels by comparing virion protein band intensities with previously established AAV standards.

### Intravitreal injection

Mice were anesthetized by intraperitoneal (i.p.) injection of 30 mg/kg Zoletil and 10 mg/kg Xylazine in PBS. Injections were performed using procedures similar to those described previously (Ali et al., 1998; Derksen et al., 2002). Drugs or AAVs were injected into the vitreous cavity at 2 μL/eye. iNampt (HY-12971, MedChemExpress) was injected at 0.417 mg/ml, LCA at 0.3125 mg/ml, NR at 1 mg/ml, and NAM at 2.5 mg/ml. For AAV injections, the dose of AAV-Rho-Nmrk1 was ≈1.67 × 10^10^ vg/eye, and the dose of AAV-RedO-H2GFP was ≈ 3 × 10^9^ vg/eye. AAV-RedO-H2BGFP was co-injected with AAV-Rho-Nmrk1 as a reporter for successful infection. The dose of AAV-Rho-mitoRFP was ≈7.6 × 10^9^ vg/eye, and the dose of AAV-SynP136-H2BGFP was ≈2 × 10^9^ vg/eye. AAV-SynP136-H2BGFP was co-injected with AAV-Rho-mitoRFP as an AAV reporter.

### Nicotinamide systemic administration

Twenty-month-old mice received NAM at 1000 mg/kg by daily intraperitoneal injection for 8 weeks. Another group of 20-month-old mice received water injections as a control for vehicle. Mice were observed to be hyperactive with NAM treatment than normal.

### Visually guided behavioral assays in mice

The scotopic optomotor response was measured using OptoDrum (Striatech, Germany) at a background of 6.3 x 10^-5^ cd/m^2^, as previously described (Kolesnikov et al., 2010; Umino et al., 2008). Two eyes from the same animal responded to different direction of grating rotation, thus were measured independently (Douglas et al., 2005). The rotation speed was 6 deg/sec. Spatial contrast sensitivity was measured at a spatial frequency of 0.128 cyc/deg. Contrast measurements began at 99.72%, the highest value, and were gradually decreased using an automated computer protocol until the threshold was reached. Eyes without a detectable response were recorded at the highest detection limit of 100%. Visual acuity was defined as the spatial-frequency threshold for gratings with 99.72% contrast and was measured at the optimal speed of 6 deg/sec. Acuity was gradually increased using an automated computer protocol until the threshold was determined. Eyes without a detectable response were recorded at the lowest detection limit of 0.05 cyc/deg.

### Electroretinography

To examine rod-mediated retinal function, scotopic ERG was performed in anesthetized mouse eyes using an Espion E3 System (Diagonsys LLC), as described previously (Kolesnikov et al., 2010). Full-field ERG responses were elicited at light intensities of 10^-5^ cd·s/m², 10^-4^ cd·s/m², 10^-3^ cd·s/m², 0.01 cd·s/m², 0.0316 cd·s/m², 0.1 cd·s/m², 0.316 cd·s/m², 1 cd·s/m², 10 cd·s/m², and 100 cd·s/m². The a-wave amplitude was measured from baseline to the first negative peak, and the b-wave amplitude was measured from the a-wave peak to the secondary positive peak.

### Hybridization Chain Reaction fluorescence in situ hybridization (HCR-FISH)

Tissue was prepared as described above. HCR-FISH probes were designed according to previously described principles (Choi et al., 2018; Shah et al., 2016). Each probe was 20 nt long, complementary to the target mRNA sequence, and carried a split initiator. Each probe set contained no more than 20 probe pairs. BLAST was used to confirm unique binding to the target mRNA of interest. Oligo probes were synthesized by GENEWIZ. The B1 amplifier was purchased from Molecular Instruments, and the corresponding protocol was followed. Slides were imaged using a confocal microscope (Stellaris5, Leica) with 63× objectives, and images were analyzed using ImageJ software.

### In vitro expression of human RIBEYE

This work was performed by Viva Biotech (Shanghai, China). The competent cell strains were BL21(DE3) Competent Cell (Stratagene, ST1007), BL21-CodonPlus (DE3)-RIL Competent Cell (CP; Stratagene, ST1025), and BL21-Gold (DE3) Competent Cell (Gold; Stratagene, ST1008). pET28a-His-TEV-Ctbp2 was synthesized, and transformed cells were incubated in LB culture or auto-inducing culture at 37 °C and 220 rpm until the optical density at 600nm (OD600) reached 0.8 OD (≈6.40 × 10 /mL). Protein expression was induced with 0.2 mM or 0.3 mM IPTG, followed by incubation at 30 °C for 4 h or at 16°C overnight. Cell pellets were resuspended in 1 mL PBS and lysed by sonication at 200 W using 10 cycles of 3-second on and 3-second off. Homogenates were centrifuged at 13,000 rpm and 4°C for 15 min, and the supernatant and pellet were collected. Electrophoresis was performed in 1× electrophoresis solution at 220 V for 45 min. Gels were stained with 0.25% Coomassie brilliant blue solution for 30 min, washed with distilled water, and treated with decolorizing solutions until the protein bands became clear.

For Western Blot, samples were loaded and run at 90 V for 30 min. After the marker began to separate, the voltage was adjusted to 160 V, and electrophoresis continued for approximately 1 h. Bands were transferred to film at 160 V and 600 mA for 90 min. The film was cleaned with 1× TBST, blocked with milk, and incubated with primary antibody at room temperature for 1 h, followed by secondary antibody at room temperature for 1 h. Developer A and developer B were mixed at a 1:1 ratio and applied evenly to a slightly dry film. The film was developed in the dark for 3 min and then placed in the instrument for exposure. Exposure time was adjusted according to band intensity, followed by mapping.

### Cell culture and plasmid transfection

HEK293 cells were transfected with the CMV-CTBP2-EGFP plasmid 24 hours after seeding into a 24-well dish using PEI. After 24 hours of culture, cells were cultured in DMEM with 300nM iNampt or vehicle (DMSO) for another 24 hours. Cells were then imaged using NIB610-FL microscope (Nexcope) with an 40× objective.

### Statistical analysis

Data were analyzed using GraphPad Prism 10 software. Comparisons between two sample groups used a two-tailed unpaired t-test, Mann-Whitney test or nested t-test. Comparisons among more than two sample groups used ANOVA followed by Bonferroni’s multiple-comparisons test or the Kruskal-Wallis test with Dunn’s test for contrast sensitivity assays. Details are provided in the figure legends.

### Use of AI-assisted writing tools

During preparation of this work, the authors used the Xue Lab Agent built on OpenClaw (powered by ChatGPT) to polish and restructure the final manuscript. The authors reviewed all outputs, edited them as needed, and take full responsibility for the manuscript’s content.

## Acknowledgements

We thank Mu-ming Poo of the CAS Center for Excellence in Brain Science and Intelligence Technology, as well as Chengyu Li, Huatai Xu and Shouliang Guan from Lingang Laboratory for kindly providing macaque eyes; Yuzhuo Li from Lingang Laboratory; Meng Zhu from University of Cambridge and Moshi Song for material and advisory assistances; Vladimir Kefalov from UC Irivine for feedback on the manuscript; Wenjun Wu of the Xue Lab, Optical Imaging Core Facility of the Shanghai Research Center for Brain Science, and Caohejing Biopharmaceutical Public Platform for technical support.

## Funding

This work was supported by Lingang Laboratory (Grant No. LGL-6666).

---

**Supplementary Figure 1.**
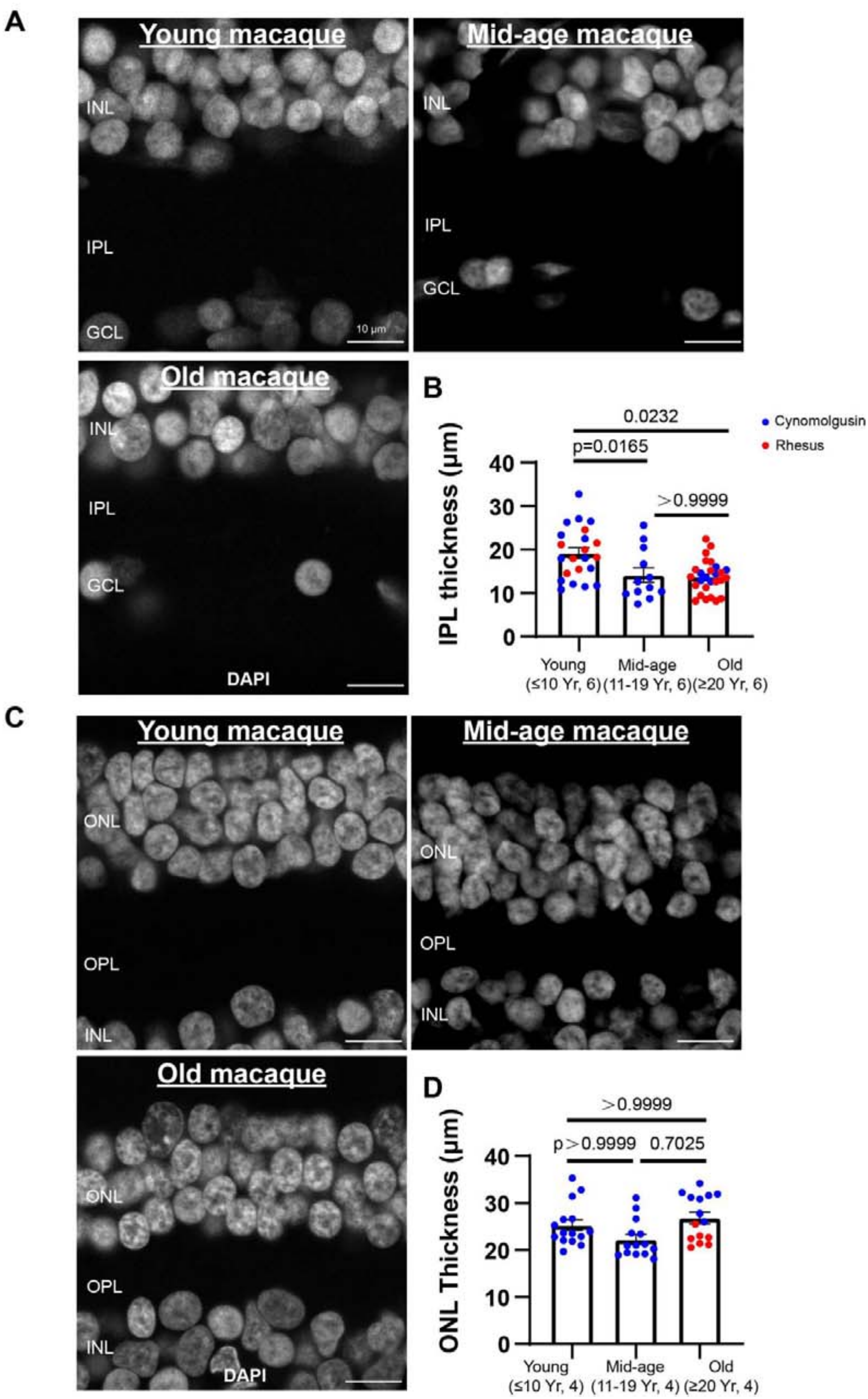
Age-related effects on ONL and IPL thickness in the mid-peripheral inferior retinas of macaques. (A) Representative DAPI images of the IPL in young, mid-aged, and old macaque mid-peripheral inferior retinas. (B) Quantification of IPL thickness across age groups. Each point represents one ROI; ages and numbers of retinas are shown in brackets. Red points indicated rhesus macaques and blue points indicate cynomolgus macaques. Data are presented as mean ± SEM; nested nested one-way ANOVA with Bonferroni’s test; p values are shown in the figure. (C) Representative DAPI images of the ONL in young (4-year-old, male, cynomolgus macaque), mid-aged (13-year-old, female, cynomolgus macaque), and old (20-year-old, male, cynomolgus macaque) macaque mid-peripheral inferior retinas (D) Quantification of ONL thickness across age groups. Each point represents one analysis trial; ages and numbers of retinas are shown in brackets. Red points indicated rhesus macaques and blue points indicate cynomolgus macaques. Data are presented as mean ± SEM; nested one-way ANOVA with Bonferroni’s test; p values are shown in the figure.

**Supplementary Figure 2.**
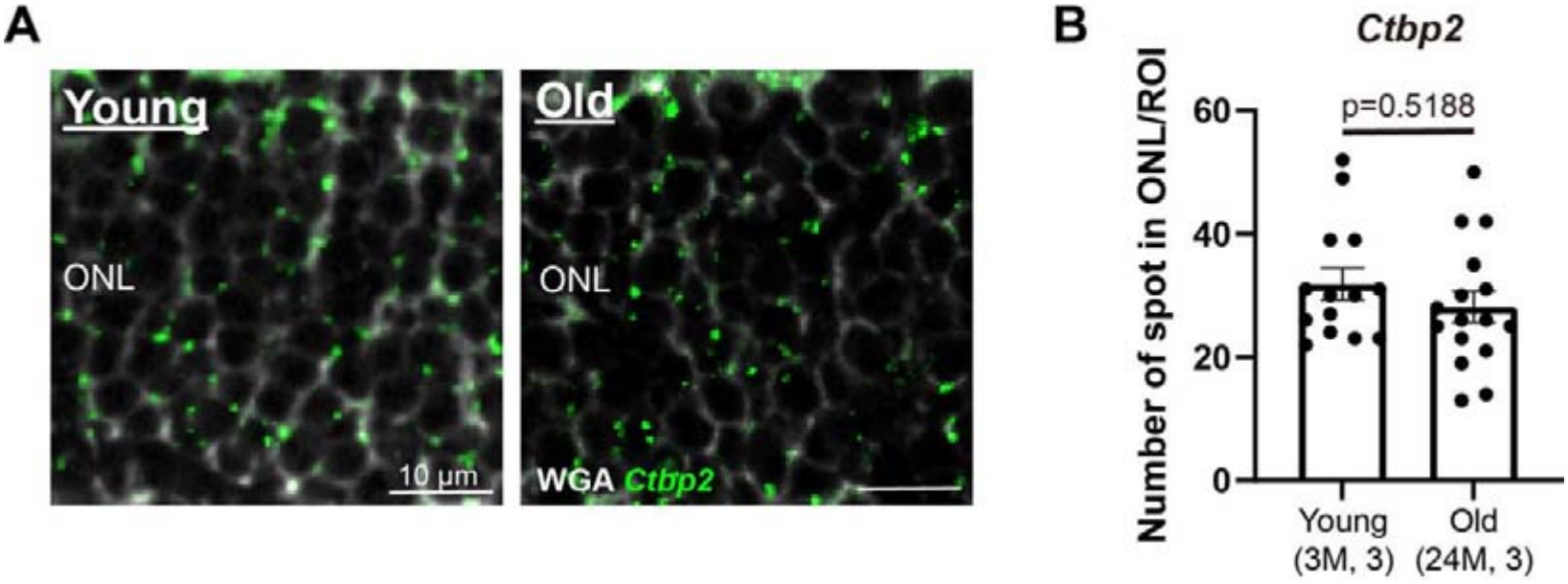
Age-related effects on Ctbp2 RNA expression in the retinas of C57BL/6J mice. (A) Representative HCR-FISH images showing *Ctbp2* (RIBEYE isoform, green) expression in the ONL of young (3-month-old) and old (24-month-old) mice. WGA is shown in white. (B) Quantification of *Ctbp2*-positive signals in the ONL of young and old mouse retinas. Each point represents one ROI; ages and numbers of retinas are shown in brackets. Data are presented as mean ± SEM; nested t test; p values are shown in the figure.

**Supplementary Figure 3.**
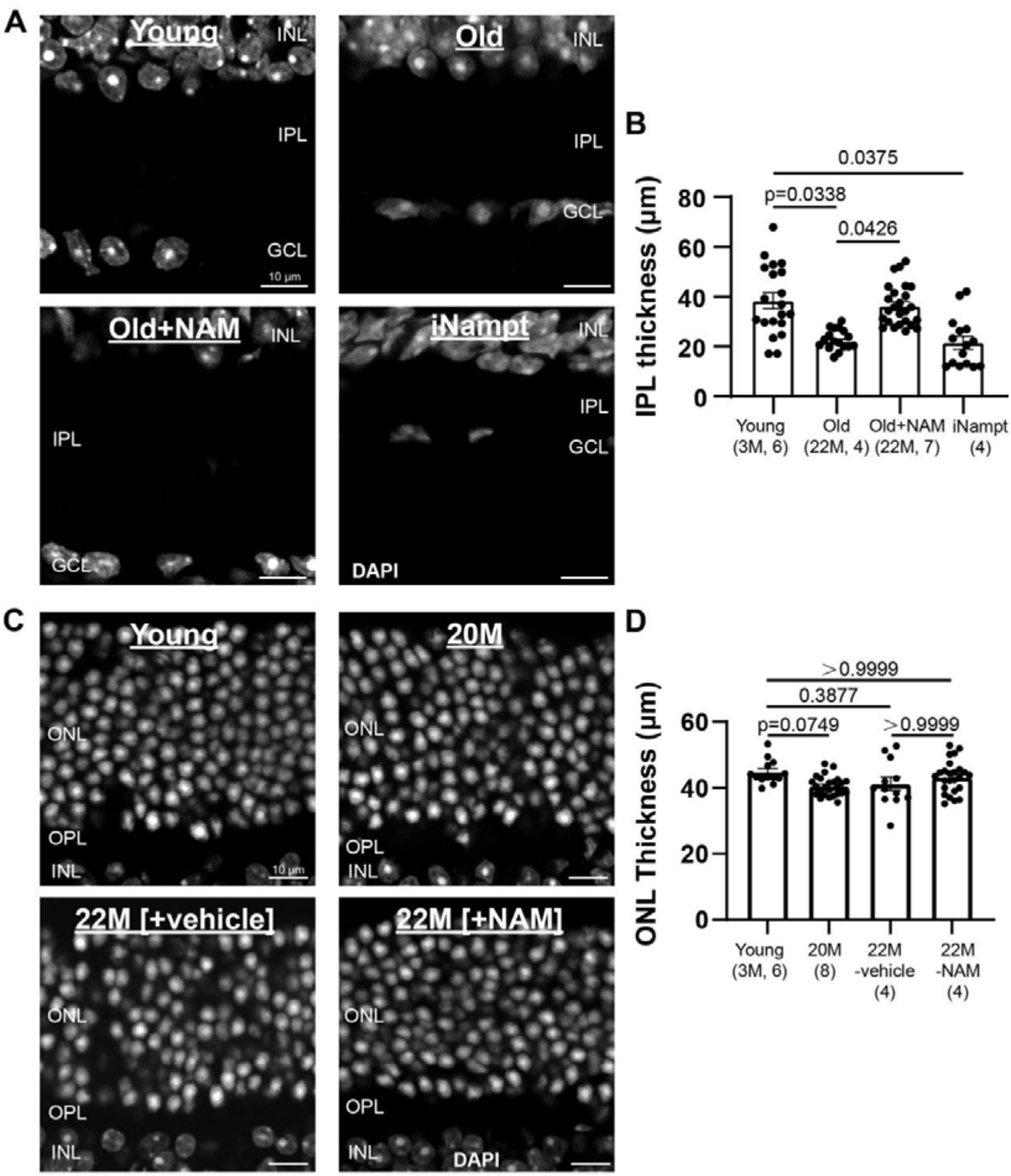
Effect of age and Nampt inhibitor on IPL and ONL of C57BL/6J mouse retinas. (A) Representative DAPI staining in young (3-month-old), old (24-month-old), naturally old NAM-treated, and iNampt-treated mouse retinas. (B) Quantification of IPL thickness across groups. Each point represents one analysis trial; ages and numbers of retinas are shown in brackets. Data are presented as mean ± SEM; nested one-way ANOVA with Bonferroni’s test; p values are shown in the figure. (C) Representative DAPI staining in retinas from young (3-month-old) mice, 20-month-old mice, and 22-month-old mice treated with vehicle or NAM. (D) Quantification of ONL thickness across age groups. Each point represents one analysis trial; ages and numbers of retinas are shown in brackets. Data are presented as mean ± SEM; nested one-way ANOVA with Bonferroni’s test; p values are shown in the figure.

**Supplementary Figure 4.**
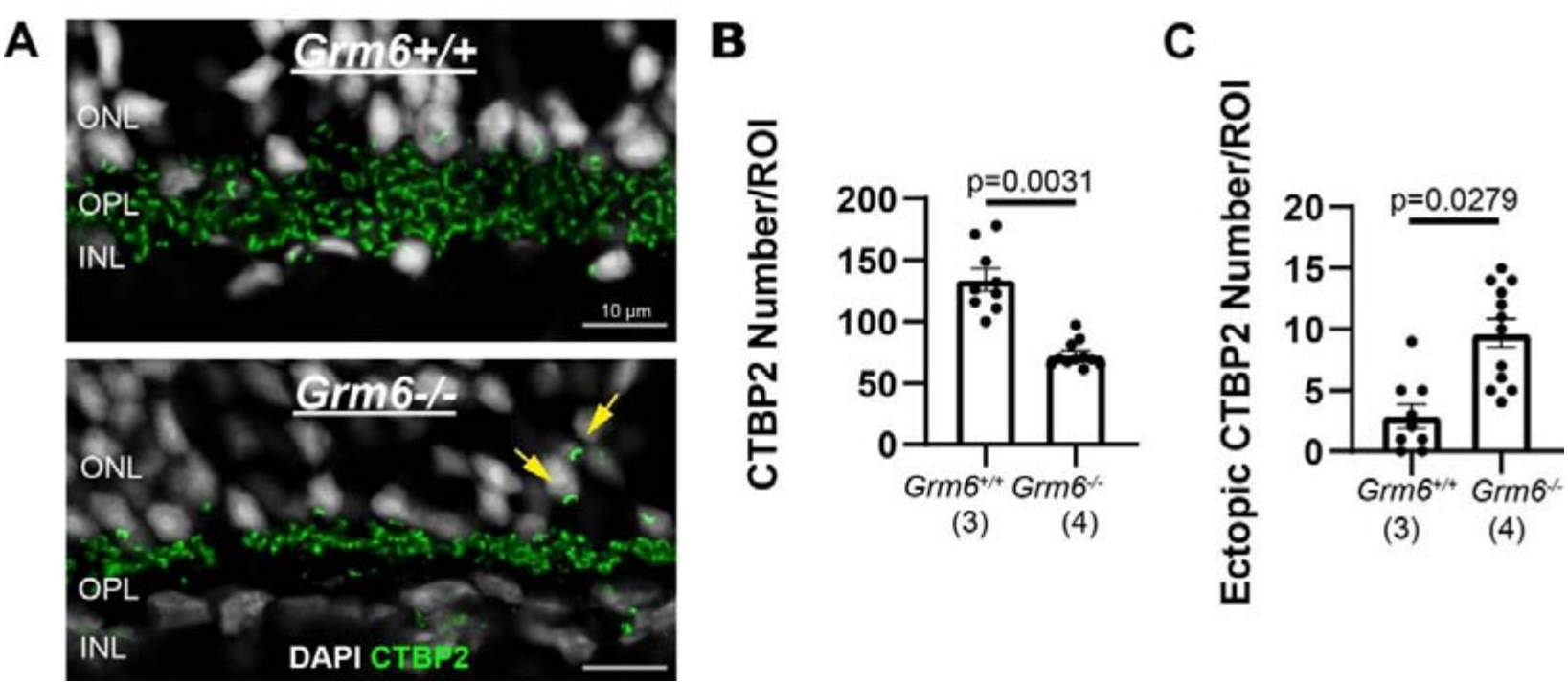
Effect of postsynaptic protein disruption on presynaptic structure in mice on C57BL/6J background. (A) Representative CTBP2 (green) staining in wild-type (Grm6+/+) and Grm6 global knockout (Grm6-/-) mouse retinas. Yellow arrows indicate ectopic CTBP2 signals in Grm6-/- mouse retinas. (B) Quantification of CTBP2 number per ROI in Grm6+/+ and Grm6-/- mouse retinas. Each point represents one ROI, and N indicates the number of retinas. Data are presented as mean ± SEM; nested t test; p values are shown in the figure. (C) Quantification of ectopic CTBP2 number per ROI in Grm6+/+ and Grm6-/- mouse retinas. Each point represents one ROI, and N indicates the number of retinas. Data are presented as mean ± SEM; nested t test; p values are shown in the figure.

**Supplementary Figure 5.**
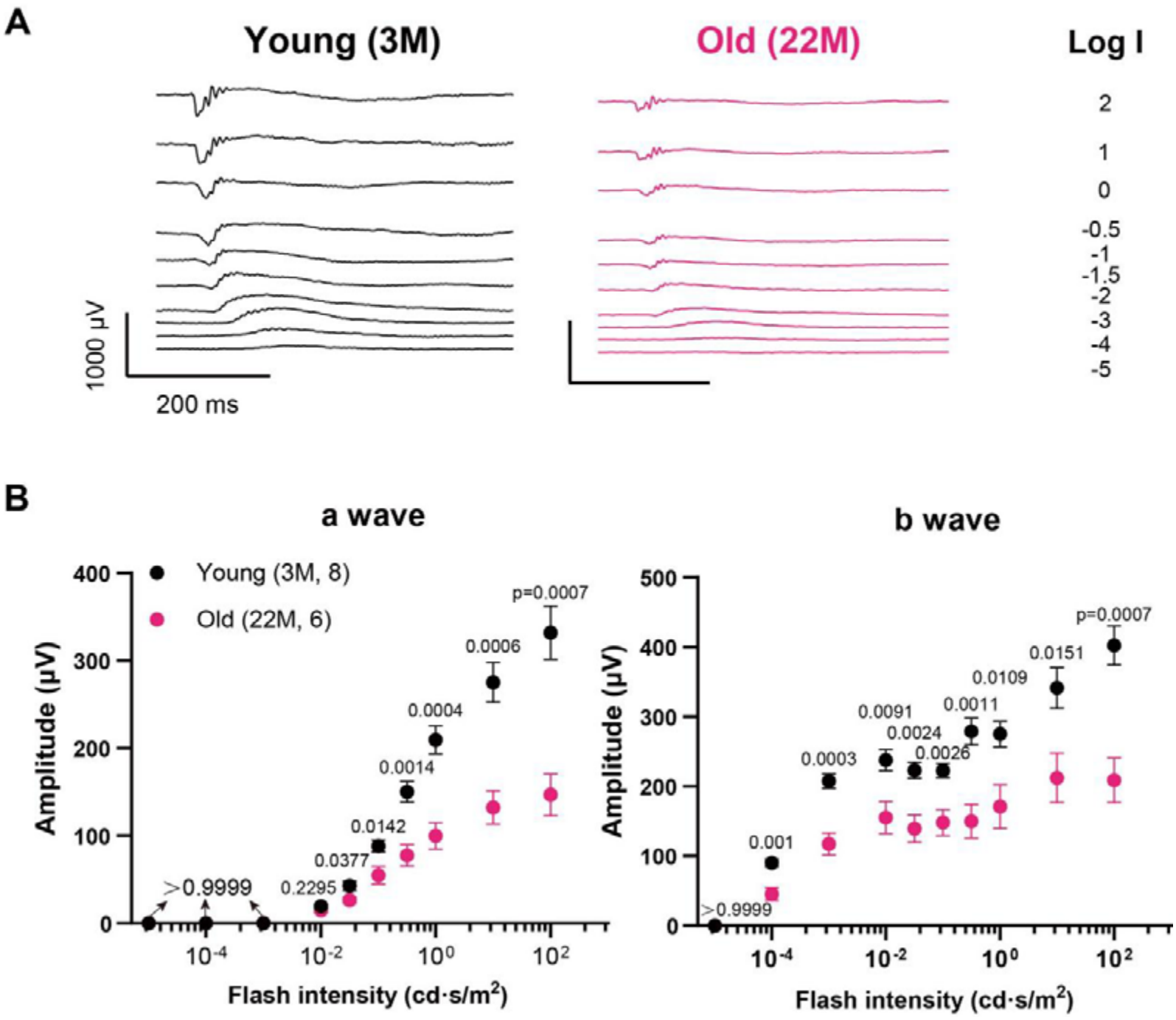
Effect of natural aging on scotopic ERG responses in C57BL/6J mice. (A) Representative scotopic ERG traces recorded from young (3-month-old) and old (22-month-old) mouse retinas at increasing flash intensities. (B) Quantification of scotopic ERG a-wave and b-wave amplitudes in young and old mouse retinas. N indicates the number of mice tested. Data are presented as mean ± SEM; multiple unpaired t tests; p values are shown in the figure.

**Supplementary Figure 6.**
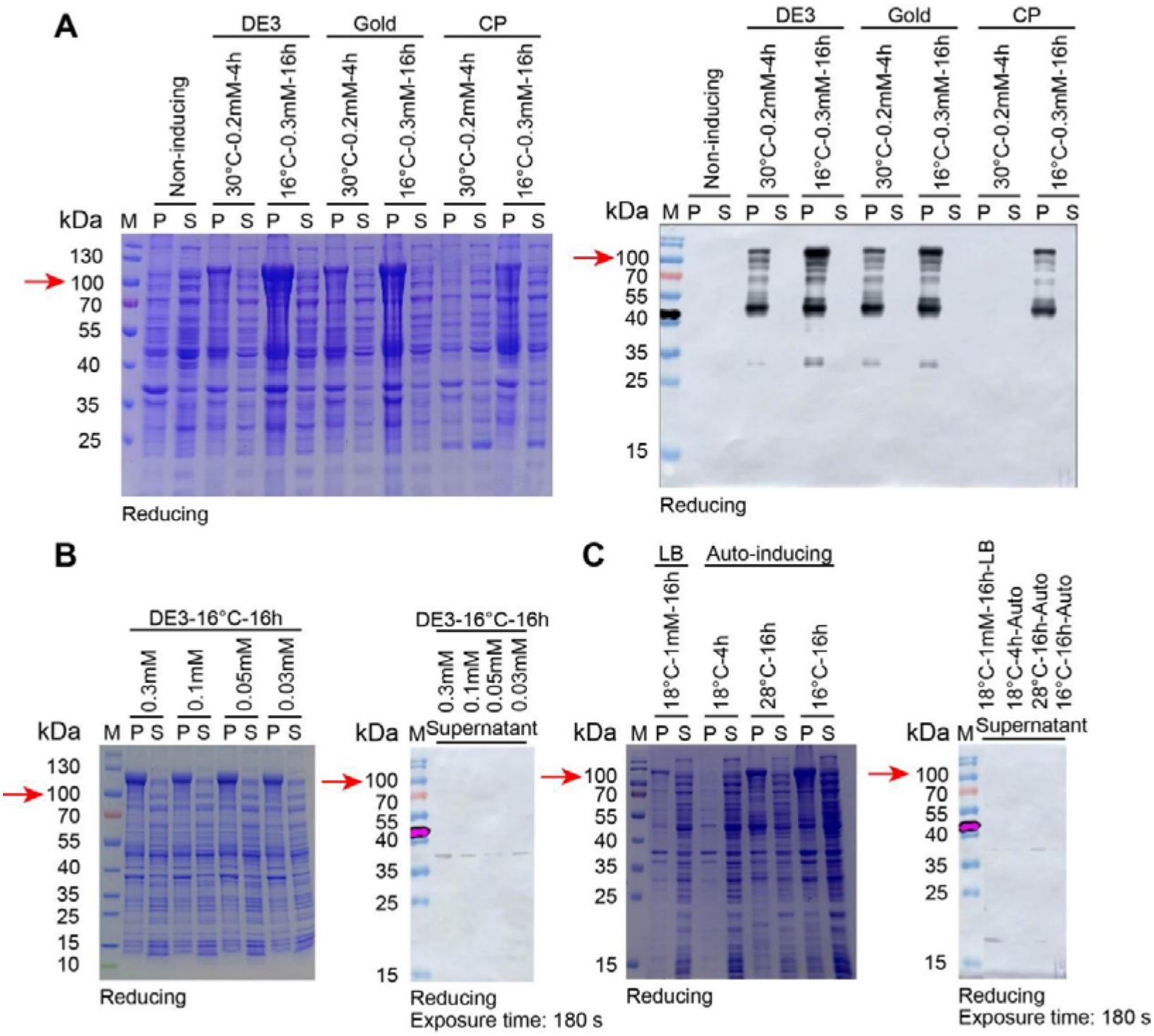
Attempts to purify human RIBEYE-CTBP2 proteins using different E. coli strains under various conditions. (A) SDS-PAGE and Western blot (WB) analyses of RIBEYE protein in BL21(DE3) competent cells (DE3), BL21-Gold (DE3) competent cells (Gold), or BL21-CodonPlus (DE3)-RIL competent cells (CP) under different induction conditions (shown in the figure). M, marker; P, pellet indicating insoluble expression; S, supernatant indicating soluble expression. Red arrows indicate the target band (108482.19 Da). (B) SDS-PAGE and WB analyses of RIBEYE protein (108482.19 Da) in the DE3 strain induced with different IPTG concentrations. (C) SDS-PAGE and WB analyses of RIBEYE protein (108482.19 Da) in the DE3 strain induced using different induction cultures.

**Supplementary Figure 7.**
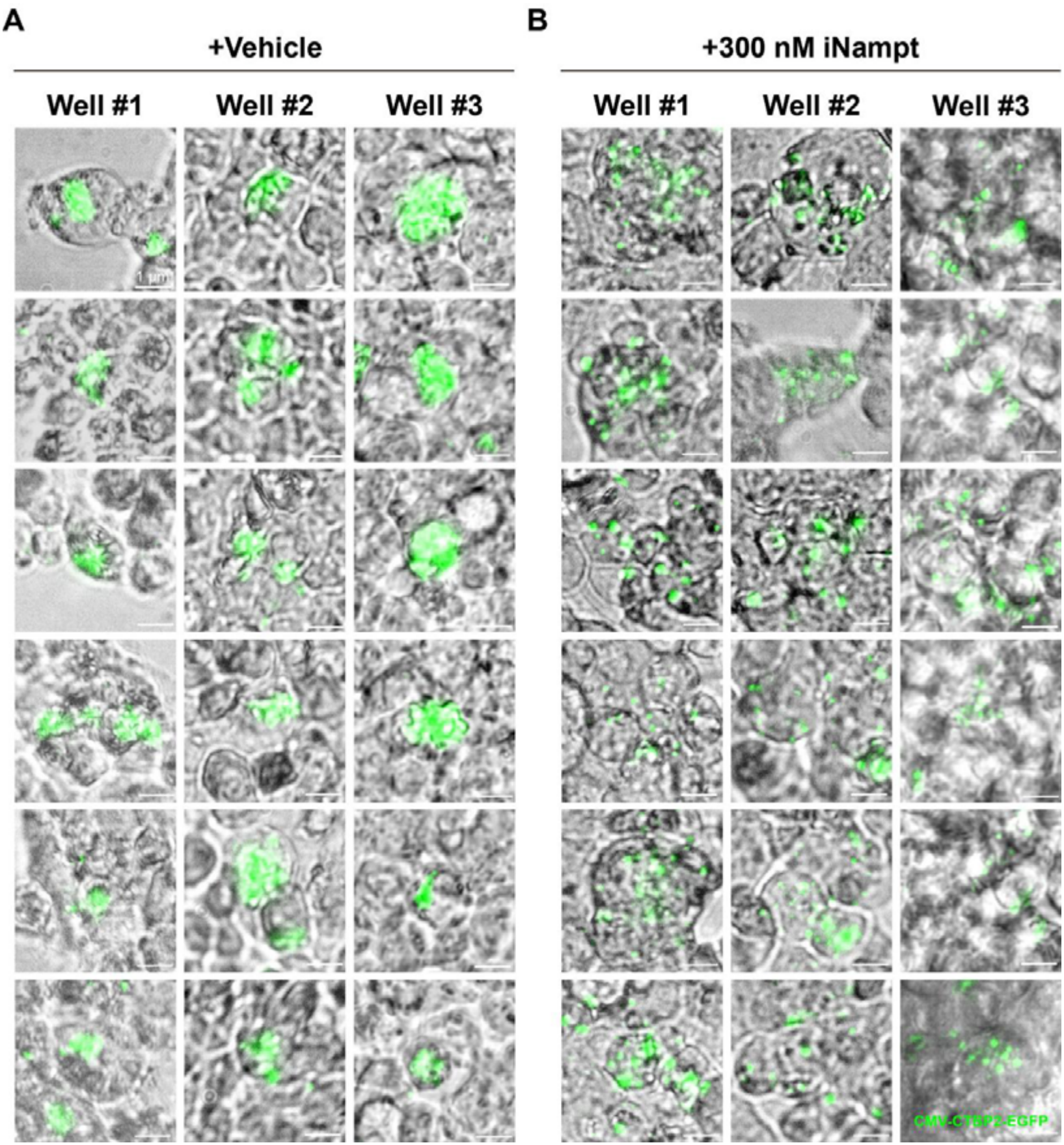
Effect of Nampt inhibitor on fluorescence signals from rat CTBP2-EGFP structure in vitro. (A) Representative images from 3 different wells of HEK-293T cells transfected withCMV-CTBP2-EGFP and treated with vehicle. (B) Representative images from 3 different wells of HEK-293T cells transfected with CMV-CTBP2-EGFP and treated with 300nM iNampt.

**Supplementary Figure 8.**
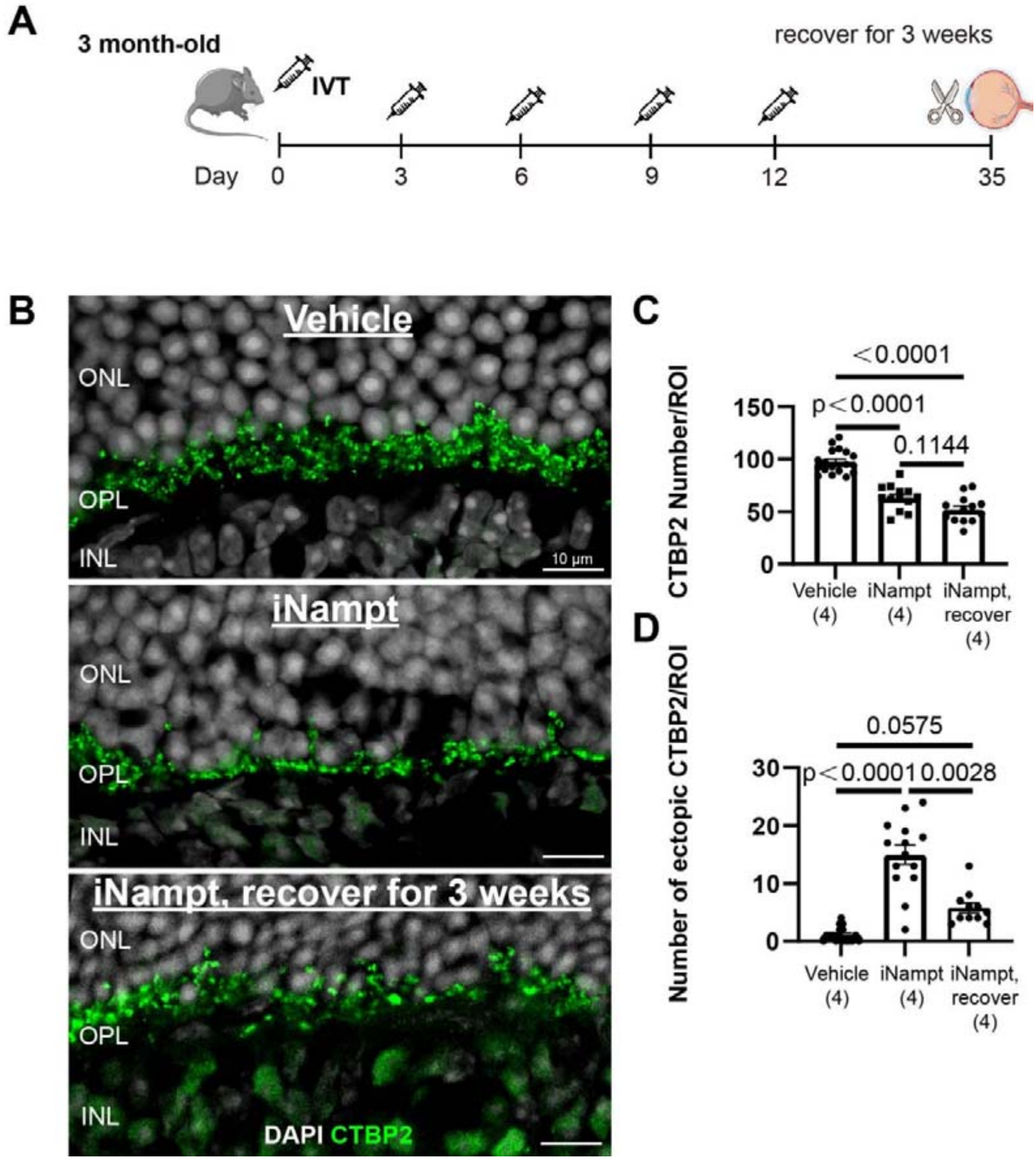
Effect of 3-week dose interruption with Nampt inhibitor induced ribbon synaptic abnormalities of C57BL/6J mice. (A) Schematic of the injection schedule. 3-month-old mice received intravitreal iNampt injections every 3 days and were then allowed to recover for 3 weeks. Retinas were collected on day 35. (B) Representative CTBP2 (green) staining in the vehicle, iNampt-treated, and recovery groups. Vehicle and iNampt groups of Figure 4E were replotted here for direct comparison with the 3-week recovery group. (C) Quantification of CTBP2 number per ROI in the vehicle, iNampt-treated, and recovery groups. Each point represents one ROI, and N indicates the number of retinas. Vehicle and iNampt groups of Figure 4F were replotted here for direct comparison with the 3-week recovery group. Data are presented as mean ± SEM; nested one-way ANOVA with Bonferroni’s test; p values are shown in the figure. (D) Quantification of ectopic CTBP2 number per ROI in the vehicle, iNampt-treated, and recovery groups. Each point represents one ROI, and N indicates the number of retinas. Vehicle and iNampt groups of Figure 4G were replotted here for direct comparison with the 3-week recovery group. Data are presented as mean ± SEM; nested one-way ANOVA with Bonferroni’s test; p values are shown in the figure.

**Supplementary Figure 9.**
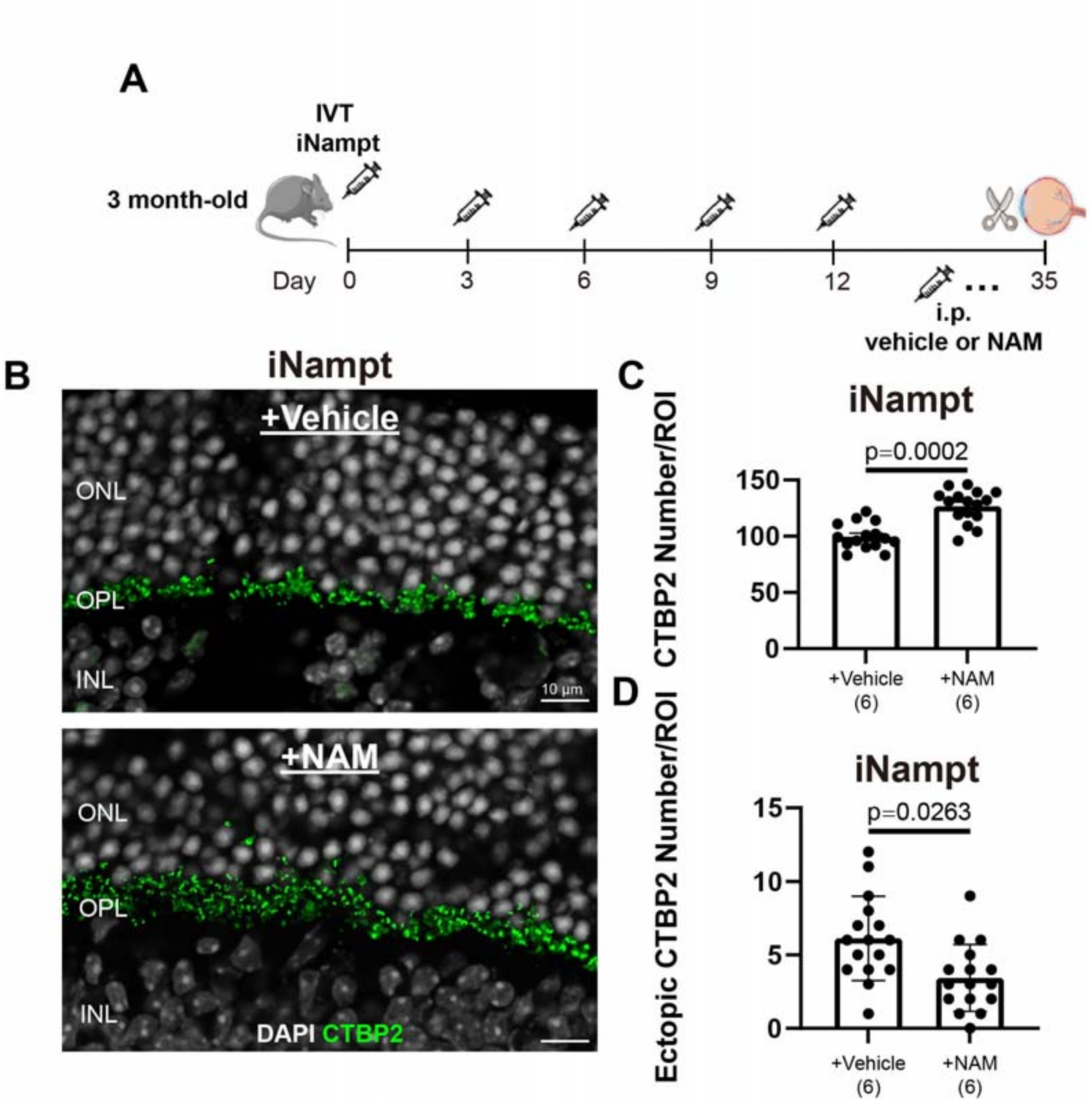
Effect of 3-week NAM treatment with Nampt inhibitor induced ribbon synaptic abnormalities of C57BL/6J mice. (A) Schematic of the injection schedule. 3-month-old mice received intravitreal iNampt injections every 3 days. Vehicle or NAM (1000mg/kg) was then administered daily by intraperitoneal injection until day 35. Retinas were collected on day 35. (B) Representative CTBP2 (green) staining in vehicle control and NAM-treated mouse retinas. (C) Quantification of CTBP2 number per ROI in vehicle control and NAM-treated groups. Each point represents one ROI, and N indicates the number of retinas. Data are presented as mean ± SEM; nested t-test; p values are shown in the figure. (D) Quantification of ectopic CTBP2 number per ROI in control and NAM-treated groups. Each point represents one ROI, and N indicates the number of retinas. Data are presented as mean ± SEM; nested t-test; p values are shown in the figure.

**Supplementary Figure 10.**
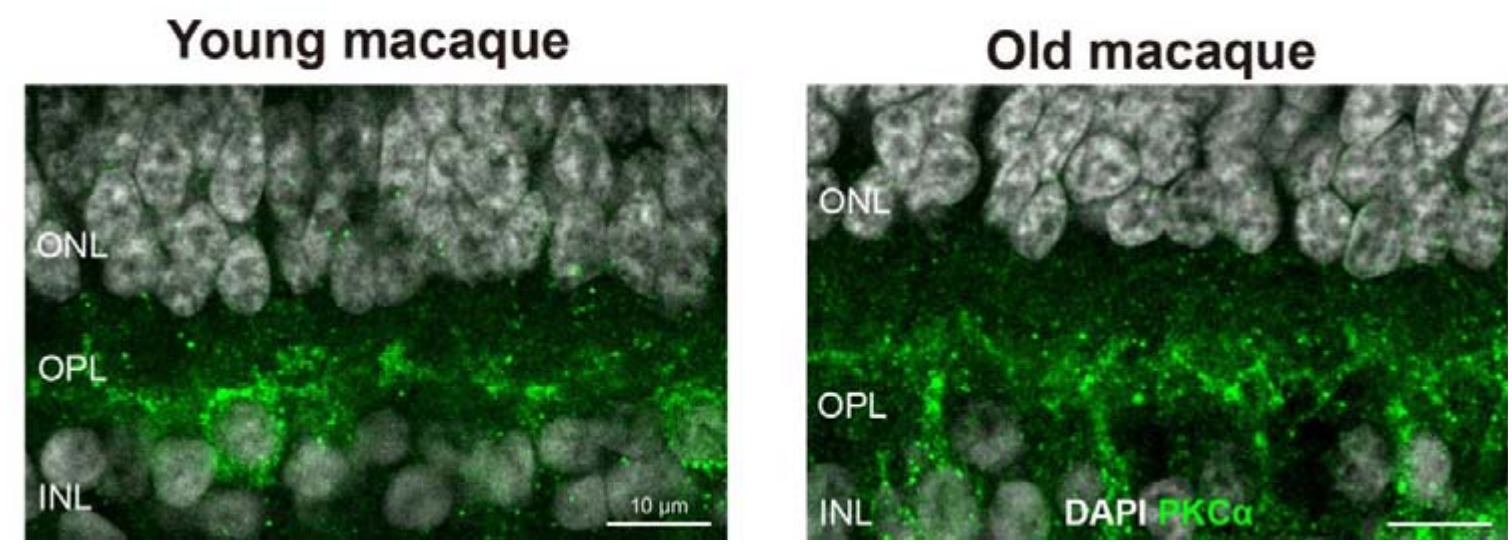
Result of PKCα antibody staining in macaque retinas.

**Supplementary Figure 11.**
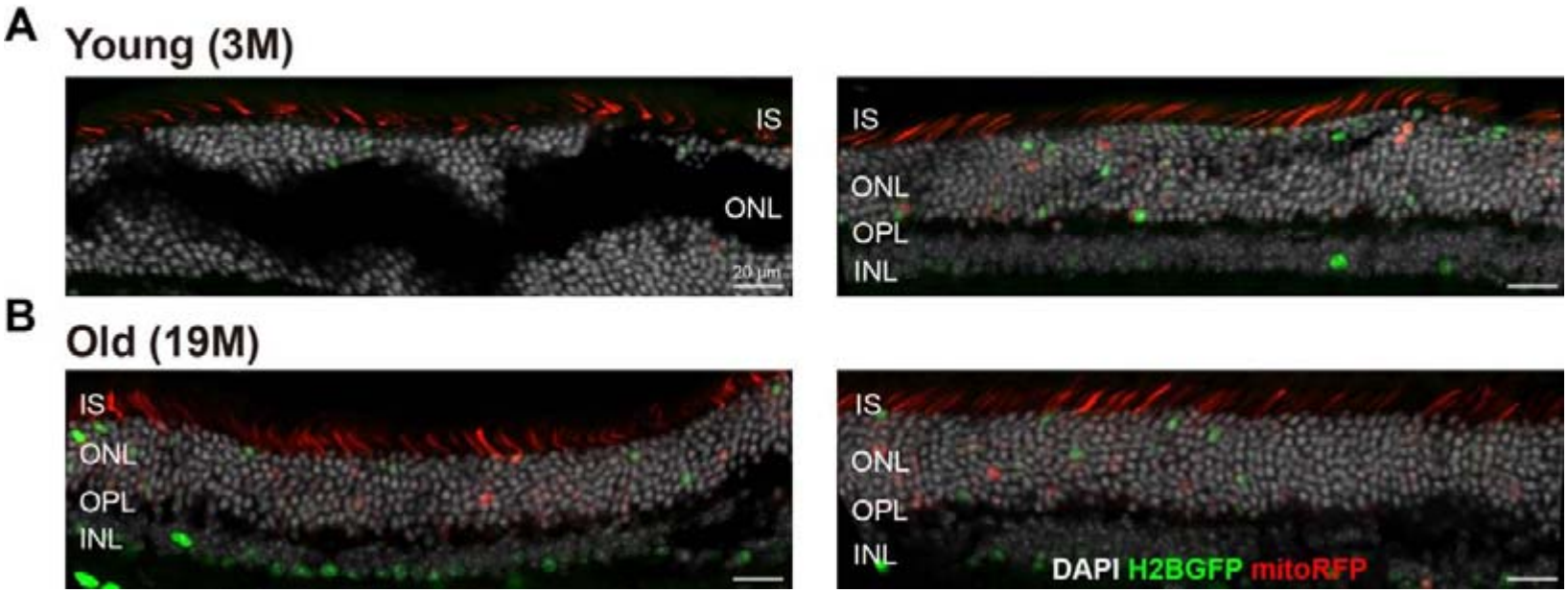
Preliminary effect of aging on rod mitochondrial health. (A) Representative images of mitoRFP (red) expression in young (3-month-old) mouse retinas. AAV-SynP136-H2BGFP (green) was co-injected to verify AAV infection. (B) Representative images of mitoRFP (red) expression in an old (19-month-old) mouse retina.

## Notes

### Competing Interest Statement

The authors have declared no competing interest.

